# The p62-Targeting Compound SQ-1 Attenuates Doxorubicin-Induced Cardiomyocyte Stress and Alters Paracrine Signaling to Cardiac Fibroblasts

**DOI:** 10.64898/2026.12.03.771054

**Authors:** Laura K. Booth, Rachael Redgrave, Martin Galler, Xiao-Ming Sun, Lily Mathison, Marco Trevisan-Herraz, Johan Panek, Edward Fielder, Gailing Ma, Laura Walker, Maria Camacho Encina, Stephen White, Ioakim Spyridopoulos, Marion MacFarlane, Rebecca Maier, David Austin, Simon Tual-Chalot, Jason Gill, Viktor I. Korolchuk, Gavin D. Richardson

**Affiliations:** Vascular Biology and Medicine Theme, Biosciences Institute, Newcastle University, Newcastle upon Tyne, UK; Newcastle University Centre for Cancer, Translational and Clinical Research Institute, Newcastle University, Newcastle upon Tyne, UK; Medical Research Council Toxicology Unit, University of Cambridge, Cambridge, UK; Biosciences Institute, Faculty of Medical Sciences, Newcastle University, Newcastle upon Tyne, NE4 5PL, UK; Translational and Clinical Research Institute, Faculty of Medical Sciences, Newcastle University, Newcastle upon Tyne, NE4 5PL, UK; Academic Cardiovascular Unit, The James Cook University Hospital, South Tees NHS foundation trust, Middlesbrough, UK; Population Health Science Institute, Newcastle University, Newcastle-upon-Tyne, UK; School of Pharmacy, Translational and Clinical Research Institute, Faculty of Medical Sciences, Newcastle University, Newcastle upon Tyne, NE4 5PL, UK; Department of Clinical Chemistry, Faculty of Allied Health Sciences, Chulalongkorn University, Bangkok, Thailand

**Keywords:** Anthracyclines, Doxorubicin, Senescence, Cardiomyocyte, Autophagy, Paracrine signaling, Cardiac fibroblasts, Myocardial remodeling, Growth differentiation factor 15 (GDF-15), Sequestosome-1 (p62), Cardiotoxicity

## Abstract

**Background:** How transient anthracycline exposure contributes to progressive myocardial remodeling remains unclear. Persistent senescence-associated signaling from injured cardiomyocytes may contribute to this process.

**Objectives:** To determine whether brief doxorubicin exposure induces a persistent senescence response in human cardiomyocytes, alters paracrine signaling to cardiac fibroblasts, and whether enhancing autophagy via SQ-1 priming attenuates these responses.

**Methods:** Bulk RNA sequencing profiled human induced pluripotent stem cell–derived cardiomyocytes 10 days after a 3-hour exposure to doxorubicin (500 nM), with or without SQ-1 priming, and human cardiac fibroblasts after 4 days in cardiomyocyte-conditioned medium. Differential expression and gene set enrichment analyses characterized both responses.

**Results:** Brief doxorubicin exposure induced a persistent senescence-associated transcriptional response in human cardiomyocytes. Conditioned medium from these cells increased expression of extracellular matrix and contractile activation genes in cardiac fibroblasts. SQ-1 priming attenuated selected cardiomyocyte responses, including the rise in extracellular GDF-15, and partially opposed the fibroblast transcriptional response.

**Conclusions:** Persistent senescence-associated signaling from doxorubicin-injured cardiomyocytes may contribute to myocardial remodeling through its effects on cardiac fibroblasts. SQ-1 priming suggests that this response can be modified around the time of anthracycline exposure. GDF-15 and other components of the cardiomyocyte senescence-associated secretory phenotype warrant evaluation as circulating biomarkers of late anthracycline cardiotoxicity.

## Introduction

Anthracyclines, such as doxorubicin, remain essential in the management of many solid tumors and hematological malignancies. Their use is limited by cardiotoxicity that can progress to heart failure years after treatment ends (1). While myocardial injury during treatment involves topoisomerase IIβ-mediated DNA damage, mitochondrial dysfunction, and impaired autophagic flux (2,3), the cellular mechanisms that bridge transient doxorubicin exposure to chronic myocardial remodeling remain incompletely defined.

Cellular senescence may link transient doxorubicin injury to chronic myocardial remodeling by sustaining paracrine signaling after drug withdrawal. First described in proliferating cells as stable cell-cycle arrest, senescence can also manifest as a persistent stress response in postmitotic cardiomyocytes. DNA damage and mitochondrial oxidative stress can engage p21- and p16-associated pathways and promote the release of inflammatory and tissue-remodeling factors, collectively termed the senescence-associated secretory phenotype (SASP) (4). Senescence-associated changes have been observed after doxorubicin exposure in preclinical models, human hearts and human induced pluripotent stem cell-derived cardiomyocytes (hiPSC-CMs). In preclinical studies, senescent-cell clearance improved cardiac function after chemotherapy (4,5). Growth differentiation factor-15 (GDF-15) is a stress-responsive secreted factor associated with cardiomyocyte senescence. We previously found increased *Gdf15* expression in aged mouse cardiomyocytes exhibiting features of senescence (4). In a prospective cohort of women receiving anthracyclines and/or trastuzumab for breast cancer, Wilcox et al. found that early increases in circulating GDF-15 were associated with subsequent declines in LVEF and worsening longitudinal strain. Together, these observations provide a clinical rationale for testing whether persistent senescence-associated signaling from doxorubicin-injured cardiomyocytes contributes to adverse myocardial remodeling after treatment. Whether signals released by doxorubicin-injured cardiomyocytes during recovery can alter remodeling-related gene expression in neighboring cardiac fibroblasts remains unclear.

We previously showed that SQ-1 promotes p62 (SQSTM1) oligomerization, restores basal mitophagy and attenuates senescence-associated inflammation in primary human cells (6,7). We therefore tested whether SQ-1 priming before doxorubicin exposure could attenuate persistent cardiomyocyte stress and modify paracrine signaling to cardiac fibroblasts. We combined two independent bulk RNA-sequencing experiments in hiPSC-CMs with imaging, secretome profiling and validation in AC16 cells. To assess paracrine effects, we transferred medium collected from hiPSC-CMs during recovery to primary human cardiac fibroblasts. A 3-hour doxorubicin exposure induced a senescence-associated program that remained detectable in cardiomyocytes 10 days later. Conditioned medium from doxorubicin-exposed cardiomyocytes altered remodeling-related gene expression in recipient fibroblasts. SQ-1 priming attenuated selected cardiomyocyte stress responses, including the rise in extracellular GDF-15, and partially opposed the fibroblast transcriptional response. In a separate short-term MCF-7 assay, doxorubicin reduced cell viability to a similar extent with and without SQ-1 pretreatment.

## Methods

All experiments were approved by Newcastle University’s ethics board. hiPSC-CMs received doxorubicin (500 nM) or vehicle for 3 hours, with or without the p62-targeting compound SQ-1 (30 µM) from 21 hours before exposure until washout. Bulk RNA sequencing profiled hiPSC-CMs on day 10 and primary human cardiac fibroblasts after 4 days in medium conditioned by hiPSC-CMs on recovery days 2–4. Imaging assessed nuclear p21, mitochondrial morphology and LC3/p62 puncta. See supplemental Methods for details.

### Statistical analysis

Assay data are mean ± SEM. Statistics performed using GraphPad Prism 11.2.0. Significance threshold *P* < 0.05. Details of statistical test performed indicated in figure legend.

## Results

### Transient doxorubicin exposure induces persistent cardiomyocyte senescence

hiPSC-CMs were exposed to a 3-hour 500 nM doxorubicin regimen and allowed to recover for 10 days (**Figure 1A**). Principal component analysis separated samples by treatment group (**Figure 1B**), whilst hierarchical clustering identified global differences in gene expression (**Figure 1C**). Using a log_2_ fold change (log_2_FC) cutoff of > |0.58| with a padj <0.05, 832 transcripts were significantly changed by doxorubicin exposure (588 decreased, 244 increased, **Figure 1D**). Genes associated with cellular stress and cardiovascular pathophysiology were markedly dysregulated in doxorubicin-exposed cardiomyocytes (**Figure 1E**). Canonical cardiovascular stress markers (*NPPA*, *NPPB*, and *GDF15*) were significantly upregulated, alongside the apoptotic receptor *FAS* and secreted cytokine and extracellular matrix (ECM) regulators including *LIF*, *IGFBP7*, and *TIMP1*. Although cardiomyocytes are post-mitotic, they retain the capacity for endoreplication, driving multinucleation and polyploidy as a compensatory response to cellular stress (8,9). Suggesting suppression of endoreplication and senescence induction, an upregulation classical senescence cell-cycle inhibitors *CDKN1A* and *PURPL* was observed accompanied by downregulation of DNA replication genes, including *CDK1*, *CDC20*, *PLK1*, *ECT2*, and *PKN3*. Consistent with a doxorubicin impaired autophagic flux (10–12), the late-stage autophagy adaptor *GABARAPL1,* which transcriptionally induced as a compensatory response to impaired proteostasis and stalled clearance (13,14), was significantly increased. Gene set enrichment analysis (GSEA) further revealed a coordinated suppression of cell-cycle programmes alongside robust activation of cellular stress and secretory pathways (**Figure 1F**). Specifically, p53, TNF-α signaling via NF-κB, IL-2/STAT5, IL-6/JAK/STAT3, and protein-secretion signatures were significantly positively enriched, whereas E2F targets, G2/M checkpoint, and mitotic-spindle signatures were significantly negatively enriched.

**Figure 1.**
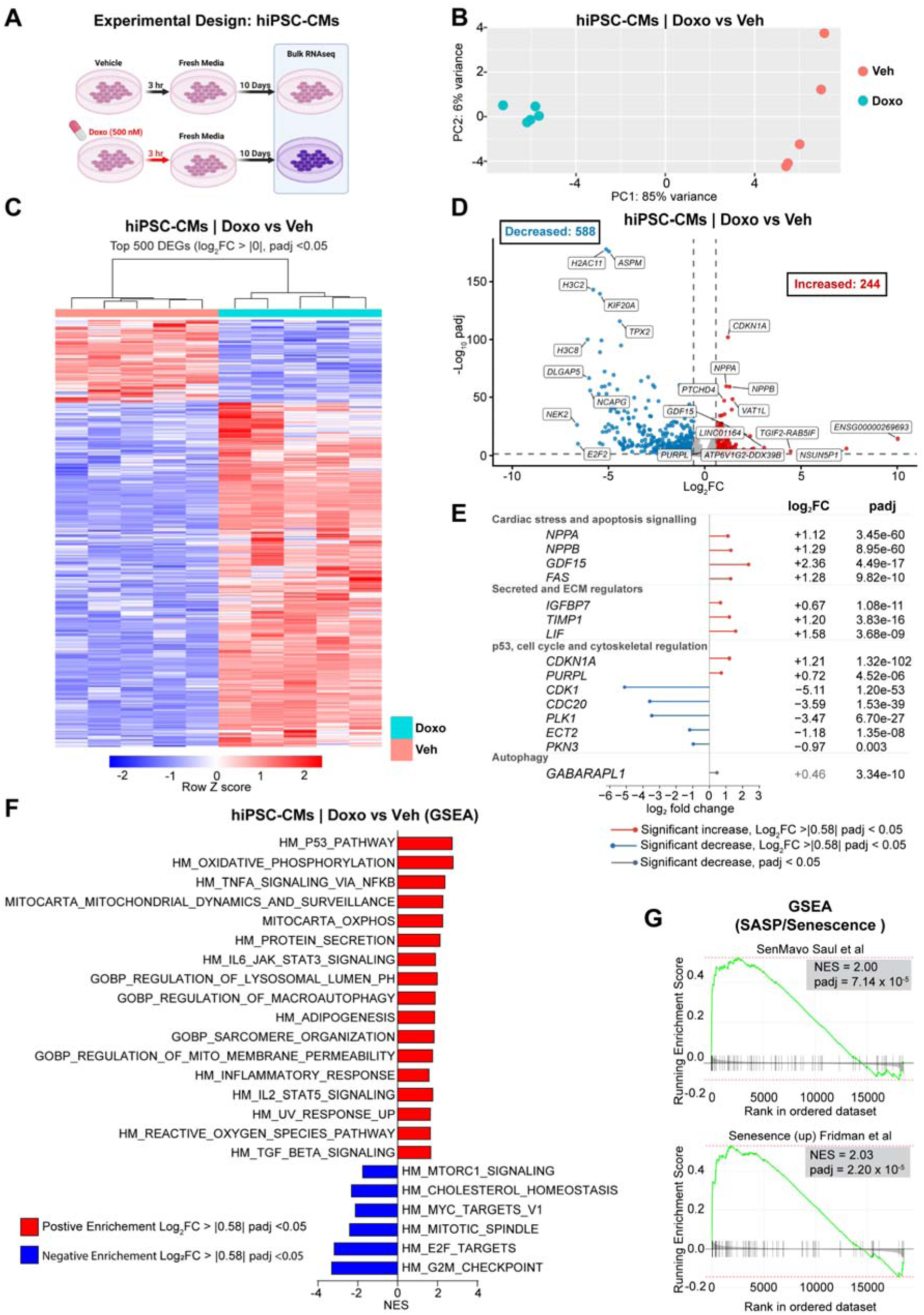
Transient doxorubicin exposure establishes persistent transcriptomic changes in hiPSC-cardiomyocytes. (A) Experimental Design (B) Principal component analysis of RNAseq (n = 5 per group). (C) Clustered expression heatmap. (D) Volcano plot (padj < 0.05 and |log₂ fold change| > 0.58). (E) Selected gene-level changes (padj < 0.05). (F) Selected GSEA enrichment scores. (G) Enrichment plots of published gene sets. NES, normalized enrichment score.

In parallel, gene sets related to oxidative phosphorylation, mitochondrial dynamics and surveillance, regulation of lysosomal lumen pH, and macroautophagy were positively enriched, while the mTORC1 signaling gene set was negatively enriched (**Figure 1F**), changes indicating a sustained transcriptional response involving mitochondrial and lysosomal quality control. Given this marked repression of cell-cycle machinery and the established role of myocardial senescence in anthracycline-induced cardiotoxicity (5), we next tested whether externally validated senescence and SASP gene panels were enriched at day 10 post-exposure. Both the SenMayo (15) and Fridman et al. (16) gene sets significantly positively enriched (**Figure 1G**).

Selected transcriptomic findings were supported by protein-level, morphological and qPCR assays in hiPSC-CMs. Ten days after doxorubicin exposure, hiPSC-CMs showed greater nuclear p21 staining intensity and larger nuclei than vehicle-treated controls (**Supplementary Figure 1A–B**). Targeted qRT-PCR confirmed the increases in *CDKN1A*, *PURPL*, *GDF15* and *NPPB* expression identified by RNA-seq at this time point (**Supplementary Figure 1C**).

We next examined AC16 cells to assess whether these responses extended to a second human cardiomyocyte model. Representative images showed more prominent nuclear p21 staining in doxorubicin-treated AC16 cells at day 10 (**Supplementary Figure 2A**). Given the enrichment of gene sets related to mitochondrial dynamics in hiPSC-CMs, we also examined mitochondrial network morphology in AC16 cells. At day 10, doxorubicin-treated cells had a larger mitochondrial footprint, shorter mean branch length and more ring-shaped (‘doughnut’) mitochondria per cell than vehicle-treated controls. Mean summed branch length per network did not differ significantly between groups (**Supplementary Figure 2B–C**).

Further, targeted qRT-PCR in AC16 cells reproduced the direction of selected hiPSC-CM RNA-seq changes. Relative to pretreatment levels, expression of *GDF15*, *LIF* and *TIMP1* was higher, while expression of *CDC20*, *PLK1* and *PKN3* was lower (**Supplementary Figure 2D**). The increase in *GDF15* expression was accompanied by a higher concentration of GDF-15 protein in AC16 conditioned medium (**Supplementary Figure 2E**). Multiplex profiling of conditioned medium collected from AC16s (**Supplementary Figure 3A–C**) demonstrated doxorubicin-treated cultures had higher extracellular concentrations of the inflammatory mediators IL-1α, IL-6 and CCL2 (MCP-1) and the remodeling-associated growth factors FGF-2, VEGF-A and PDGF-AA than vehicle-treated controls (**Supplementary Figure 3D**).

Together, these findings show that a brief doxorubicin exposure is sufficient to establish a persistent senescence-associated state in human cardiomyocyte models. Changes in cell-cycle, inflammatory and organelle-stress programmes outlasted drug exposure and were accompanied by changes in the extracellular signals released during recovery.

### p62-targeting compound SQ-1 enhances cardiomyocyte autophagy markers without compromising doxorubicin anticancer efficacy

The persistent senescence-associated phenotype induced by brief doxorubicin exposure was accompanied by transcriptional changes in autophagy and organelle quality control. In light of previous evidence that doxorubicin impairs autophagic flux in cardiomyocytes (10), the positive enrichment of gene sets related to macroautophagy and lysosomal pH regulation, increased expression of *GABARAPL1* and *SPATA18*, and negative enrichment of the mTORC1 signaling gene set were consistent with a compensatory response to organelle stress. We therefore tested whether priming p62-mediated selective autophagy with SQ-1 before doxorubicin exposure could attenuate the persistent senescence-associated phenotype. We previously showed that SQ-1 promotes oligomerization of the selective autophagy receptor p62 (SQSTM1) and enhances clearance of damaged mitochondria, attenuating senescence-associated markers and inflammatory SASP factors in primary human dermal fibroblasts (6,7). We therefore tested whether SQ-1 priming before doxorubicin exposure could limit the establishment of a persistent senescence-associated phenotype in cardiomyocytes. hiPSC-CMs were primed with SQ-1 for 21 hours before a 3-hour exposure to doxorubicin or vehicle. Immediately after exposure, SQ-1 increased both the number of LC3 and p62 puncta per nucleus and the mean fluorescence intensity per punctum in vehicle- and doxorubicin-treated cardiomyocytes (**Figure 2A–B**). Because a cardioprotective intervention during chemotherapy must preserve doxorubicin’s antitumor activity, we tested whether SQ-1 pretreatment reduced the short-term loss of viability in MCF-7 breast cancer cells (**Figure 2C**). MTS assay showed no significant increase in viability with SQ-1 pretreatment compared with vehicle pretreatment after doxorubicin exposure (**Figure 2D**).

**Figure 2.**
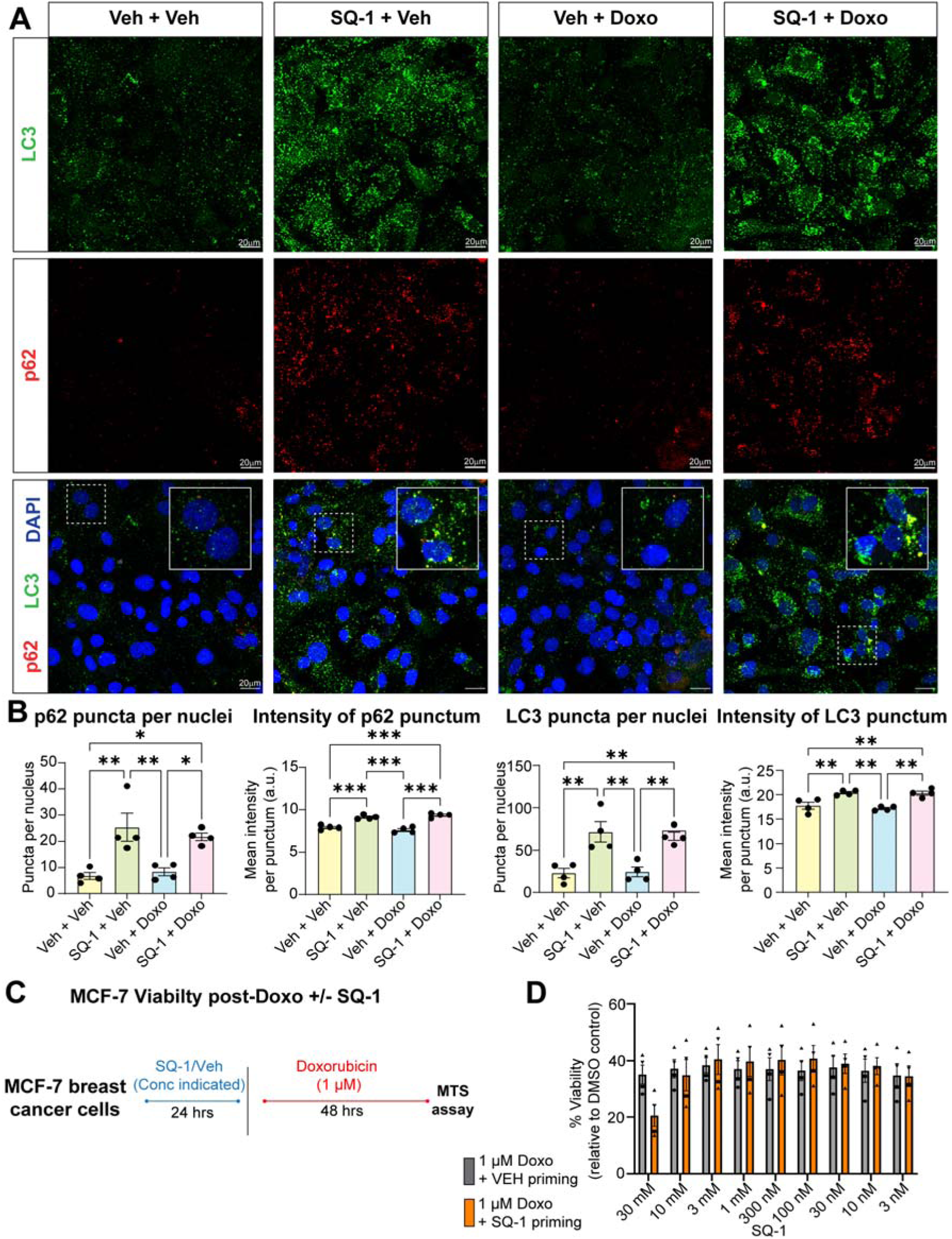
Q-1 increases LC3 and p62 puncta in cardiomyocytes. (A) Representative images of iPSC-CM immediately following Doxo/Veh exposure. LC3 (green), p62 (red) and nuclei (blue, DAPI). Inserts show magnified views of the boxed regions. Scale bars, 20 µm. (B) Quantification of p62 and LC3 puncta (normalized to nuclear count) and mean fluorescence intensity per punctum in arbitrary units (a.u.) (n = 4). (C) Experimental design for assessment of MCF-7 cell viability. (D) MCF-7 viability measured as a percentage of the DMSO control. (n = 3). For all panels data show mean +/-SEM, Two-way ANOVA, * P < 0.05, ** P < 0.01 and *** P < 0.001.

### SQ-1 priming shows selective rescue of key doxorubicin-induced gene sets in cardiomyocytes

To validate and extend these findings, a second bulk RNAseq was performed at a greater read depth, evaluating hiPSC-CMs at day 10 post-exposure with or without prior SQ-1 priming (**Figure 3A**). RNAseq demonstrated reproducibility across independent experiments (99.2% directional concordance; **Figure 3B, C**). Key pathological markers from the first study, including *NPPB*, *GDF15*, *FAS*, and *CDK1,* were reproduced alongside an expanded panel of cardiac stress and remodeling factors, such as *ANKRD1*, *RCAN1*, *SERPINE1*, *THBS1*, and *TGFB2*, without gross morphological alterations (**Supplementary Figure 4**).

**Figure 3.**
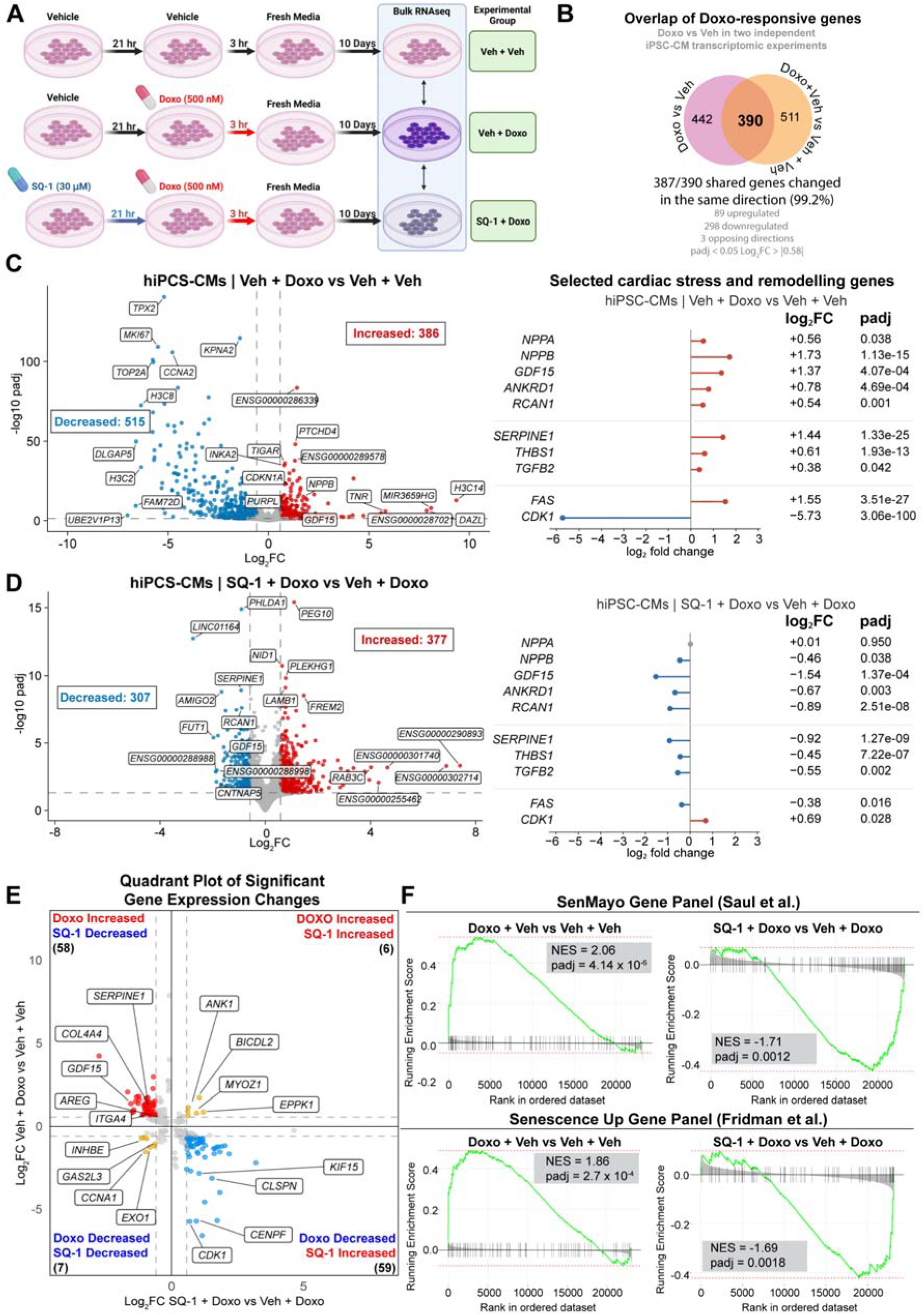
SQ-1 priming influences the transcriptional profile of cardiomyocytes exposed to doxorubicin. (A) Experimental timeline (B) Venn diagram of overlap of doxorubicin-responsive genes between the two independent RNA-seq experiments. (C and D) Volcano plots of differentially expressed genes (P < 0.05, Log_2_FC> 0.58) (left) and target panel detailing gene differential expression (right) (n = 6; adjusted). (E) Quadrant plot profiling significant paired gene expression changes between doxorubicin treatment and SQ-1 priming. Highlighted sectors resolve genes increased by doxorubicin and decreased by SQ-1 (red), inverted vice versa (blue), or the same direction (yellow). (F) GSEA running enrichment score plots for the SenMayo and Fridman panels. NES, Padj and Log^2^FC as indicated.

Cardiomyocytes primed with SQ-1 prior to doxorubicin differentially expressed 684 genes (377 increased, 307 decreased) relative to doxorubicin alone (**Figure 3D**). SQ-1 priming attenuated the upregulation of stress and remodeling factors (*GDF15*, *ANKRD1*, *RCAN1*, *SERPINE1*) and partially restored the mitotic regulator *CDK1*. Similar protective trends occurred for *NPPB*, *THBS1*, *TGFB2*, and *FAS*, though their effect sizes fell just below the prespecified threshold. Quadrant plot profiling revealed that SQ-1 selectively inverted the expression of 117 doxorubicin-responsive genes (58 induced genes downregulated; 59 suppressed genes upregulated), encompassing extracellular regulators (*GDF15*, *SERPINE1*) and cell-cycle/DNA repair machinery (*CDK1*, *CENPF*) (**Figure 3E**). Conversely, a minor subset of 13 genes was exacerbated by SQ-1 priming, including *ANK1* (further upregulated) and *CCNA2* (further downregulated). Targeted GSEA showed that SQ-1 priming robustly reversed the strong doxorubicin-induced enrichment of the SenMayo and Fridman senescence gene sets (**Figure 3F**).

Untargeted GSEA revealed that doxorubicin induced pathways related to p53, TNF-α/NF-κB, TGF-β, IL-2/STAT5, and inflammatory responses, while suppressing mitotic spindle assembly, heart growth, and RhoA signaling. Crucially, SQ-1 priming significantly inverted the six doxorubicin-induced Hallmark gene sets shown in (Figure 4A), showing robust negative enrichment for p53, TNF-α/NF-κB, and IL-2/STAT5 signaling, while positively enriching the mitotic spindle gene set (**Figure 4A**). At the single-gene level, SQ-1 priming significantly reduced leading-edge transcripts induced by doxorubicin, including 15 of 50 genes in the TNF-α/NF-κB pathway (*SERPINE1*, *FOSL1*, *AREG*; **Figure 4B**) and 7 of 19 in the IL-2/STAT5 pathway (*PHLDA1*, *DHRS3*; **Figure 4C**). SQ-1 also blunted p53 leading-edge targets *DRAM1* and *PLK3* (**Supplementary Figure 5**), whereas *CDKN1A* and *PURPL* showed small, non-significant decreases. Compared with vehicle, doxorubicin positively enriched gene sets for IL-6/JAK/STAT3 signaling, apoptosis and the cellular response to mechanical stimulus. Gene sets for E2F targets, the G₂/M checkpoint, DNA replication, mTORC1 signaling and peroxisomes were negatively enriched. None of these eight gene sets showed significant enrichment in the opposite direction when SQ-1-primed hiPSC-CMs were compared with cells exposed to doxorubicin alone (**Figure 4D**). Finally, SQ-1 priming similarly attenuated the persistent stress response in AC16 cardiomyocytes, evidenced by reduced *GDF15* expression (**Supplementary Figure 6A–C**).

**Figure 4.**
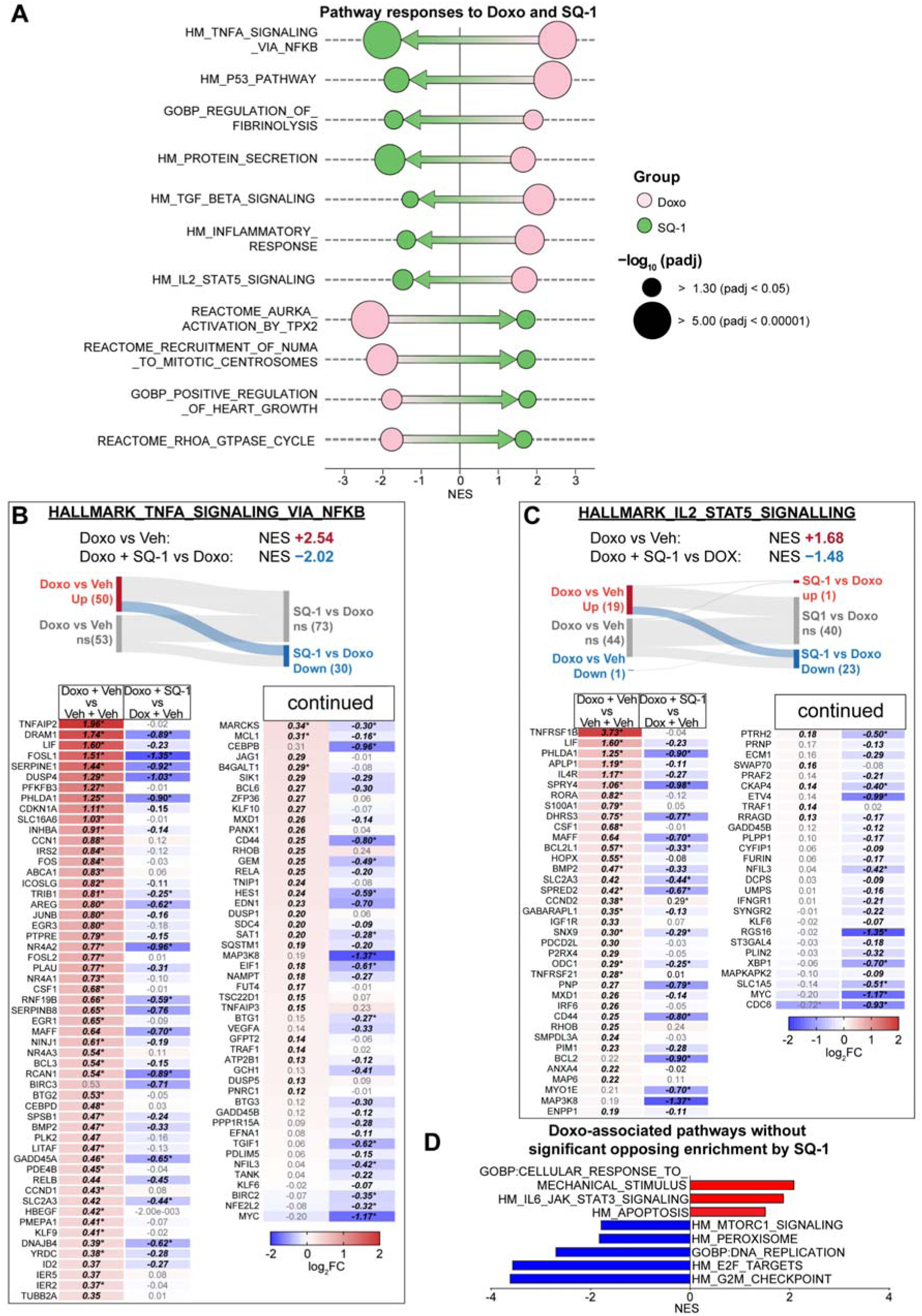
SQ-1 has a selective senomorphic effect on doxorubicin-exposed cardiomyocytes. (A) Paired t-plot mapping NES across Hallmark (HM), Reactome, and Gene Ontology pathway collections for the Doxo vs. Vehicle contrast (pink circles/right-pointing arrows) and the SQ-1 + Doxo vs. Doxo contrast (green circles/left-pointing arrows). (B, C) Gene-level dissections of pathway networks. Upper Sankey diagrams map the global stream of component genes classified cleanly by altered significance boundaries (padj < 0.05) and directional trajectories across the two primary experimental contrasts without a minimum fold-change filter; asterisks indicate statistical significance (padj < 0.05). (D) Horizontal bar chart detailing doxorubicin-associated networks that escape or run counter to SQ-1-mediated reversal, (NES padj < 0.05 Doxo vs Veh, with no significant change with SQ-1 priming). NES, Normalized enrichment scores. NS, non-significant; ConM, conditioned medium; Veh, vehicle; Doxo, doxorubicin.

### SQ-1 attenuates the cytokine profile of doxorubicin-exposed hiPSC derived cardiomyocytes

A fundamental hallmark of the cardiomyocyte senescent phenotype is the activation of a pro-inflammatory secretory profile, with GDF-15 acting as a primary marker expressed by senescent myocardium and an early indicator of anthracycline-induced cardiac dysfunction (4,17). We therefore investigated whether our observed transcriptional alterations translated into changes at the protein level within the hiPSC-CM secretome. Longitudinal analysis of hiPSC-CM conditioned medium confirmed a significant elevation in secreted GDF-15 concentrations following doxorubicin exposure (**Figure 5A**). Crucially, priming hiPSC-CMs with SQ-1 prior to doxorubicin insult significantly lowered secreted GDF-15 concentrations over time, with the most pronounced reduction observed at day 4 (**Figure 5A**). Based on these kinetic profiles, we focused our subsequent proteomic characterization at this day 4 peak.

**Figure 5.**
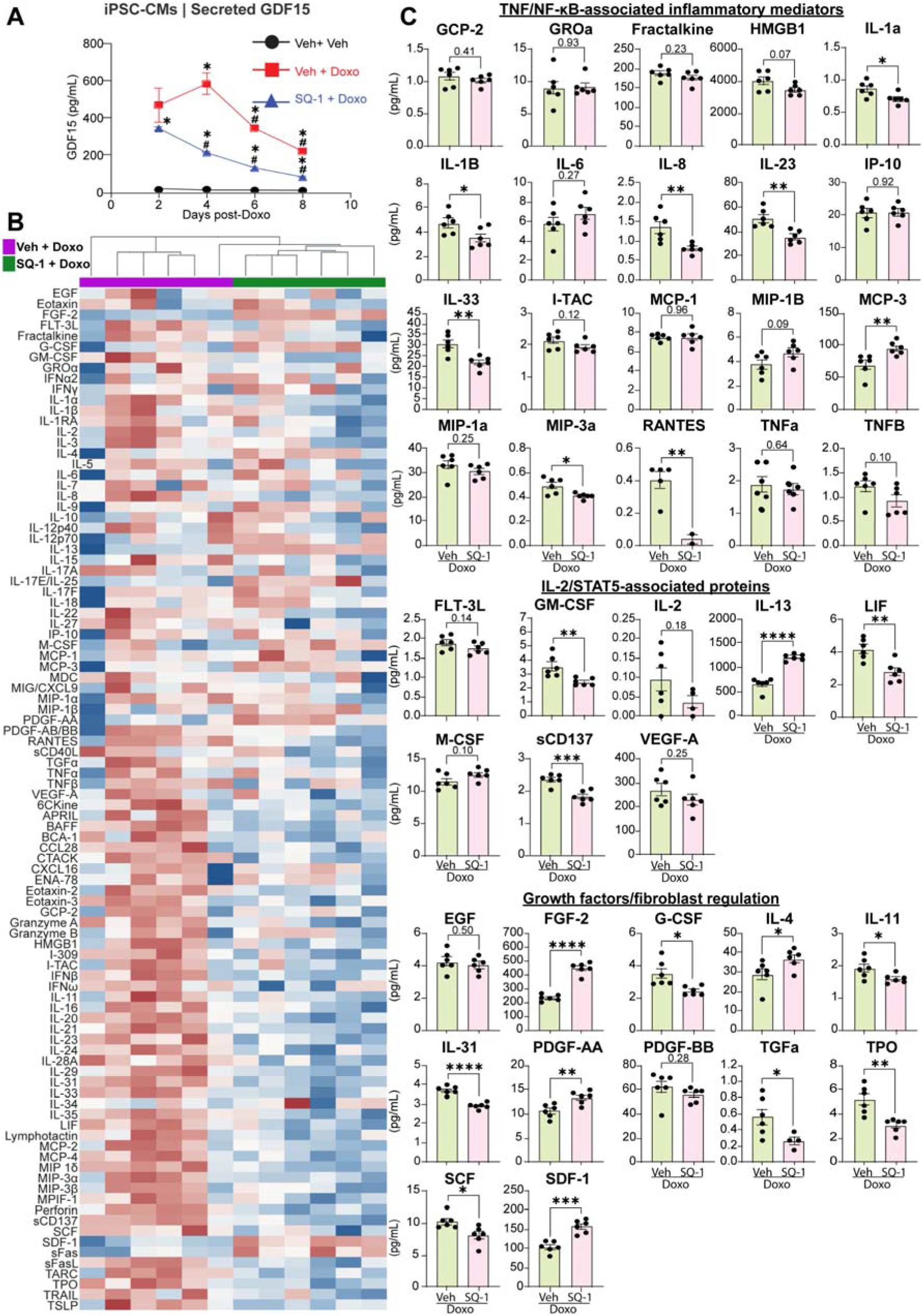
SQ-1 priming attenuates GDF-15 secretion and modulates the intracellular cytokine profile of hiPSC-cardiomyocytes following doxorubicin. (A) Quantification of secreted GDF-15 protein (n = 3). Two-way ANOVA. * and # denote significant differences (P < 0.05). (B) Row-standardized hierarchical clustering heatmap showing relative cytokine array fluorescence intensity measurements C) Absolute concentration of selected analytes, grouped by functional categories. Data are represented as mean ± SEM (n = 6 independent biological experiments). Statistical comparisons were performed using unpaired Student’s t-tests. * P < 0.05, ** P < 0.01, *** P < 0.001, and **** P < 0.0001; exact P-values are displayed where indicated.

Using a multiplexed protein array, we profiled 96 cytokines within hiPSC-CM lysates at day 4 post-exposure, with or without SQ-1 priming (**Figure 5B**). Hierarchical clustering revealed distinct separation and grouping of samples by treatment condition (**Figure 5B**). Relative to doxorubicin alone, SQ-1 priming was associated with lower lysate abundance of 45 analytes and higher abundance of 8 (*P* < 0.05). Prominent among the downregulated cohorts were core pro-inflammatory mediators that strongly aligned with our transcriptomic and GSEA pathway findings (**Figure 5C**). Specifically, SQ-1 significantly blunted the doxorubicin-induced accumulation of TNF/NF-κB-associated inflammatory mediators—including IL-1β, IL-8, IL-23, and MIP-1β—alongside substantial reductions in IL-2/STAT5-associated proteins, such as GM-CSF and sCD137 (**Figure 5C**).

Beyond canonical pathways, selective autophagy activation uniquely modulated cytotoxic and death-receptor-associated mediators (**Supplementary Figure 7**). This targeted suppression extended into a broad array of auxiliary immune-regulatory chemokines and cytokines, with SQ-1 significantly lowering additional stress-responsive elements including BAFF, BCA-1, CTACK, I-309, TARC, and various interferon and interleukin sub-families (IL-21, IL-24, IL-28A, and IL-29; **Supplementary Figure 8**). Furthermore, SQ-1 priming dynamically regulated growth factors and key paracrine fibroblast regulators (**Figure 5C**). Autophagy activation driven by SQ-1 significantly lowered the expression of pro-remodeling and angiogenic factors including FGF-2, G-CSF, IL-4, IL-11, IL-31, PDGF-AA, TGF-α, TPO, SCF, and SDF-1 (**Figure 5C**). SQ-1 priming reduced the abundance of selected inflammatory and matrix-modulating proteins in doxorubicin-exposed cardiomyocytes, suggesting that early intervention may alter the signals these cells convey to their surroundings.

### Conditioned medium from doxorubicin-exposed cardiomyocytes induces a pro-remodeling transcriptional response in cardiac fibroblasts

How senescence-associated stress in cardiomyocytes contributes to progressive myocardial dysfunction remains poorly defined. Given the induction of inflammatory and fibroblast-regulatory programmes in doxorubicin-exposed cardiomyocytes, it was hypothesized that factors released during recovery could elicit fibroblast responses associated with adverse myocardial remodeling. Medium conditioned by cardiomyocytes was transferred to human cardiac fibroblasts, and RNAseq performed (**Figure 6A**). Doxorubicin was undetectable in the conditioned-medium samples tested (**Figure 6B**). Recipient fibroblasts exposure to conditioned medium from doxorubicin treated cardiomyocytes (Veh + Doxo ConM) demonstrated 609 genes significantly altered transcripts (230 upregulated and 379 downregulated) relative to those treated with conditioned media from control cardiomyocytes (Veh + Veh ConM), (**Figure 6C**). Donor cardiomyocyte SQ-1 priming reshaped this paracrine crosstalk, altering the expression of 162 fibroblast genes (99 upregulated, 63 downregulated) relative to doxorubicin alone (**Figure 6D**). Doxorubicin-conditioned medium induced fibroblasts to upregulate genes involved in ECM organization, adhesion and contractility (**Figure 6E**). Doxorubicin-conditioned medium drove fibroblast activation, upregulating non-coding RNAs (*MEG3*, *MALAT1*), structural ECM/adhesion factors (*FN1*, *COL4A2*, *AEBP1*), contractile markers (*ACTA2*, *MYOCD*), and downstream TGF-β effectors (*SMAD3*) (**Figure 6E**). Concurrently, core mitotic cell-cycle genes (*CCNA2*, *TOP2A*, *PLK1*) and histones (*H2BC3*) were sharply downregulated, indicating coordinated cell-cycle suppression (**Figure 6E**).

**Figure 6.**
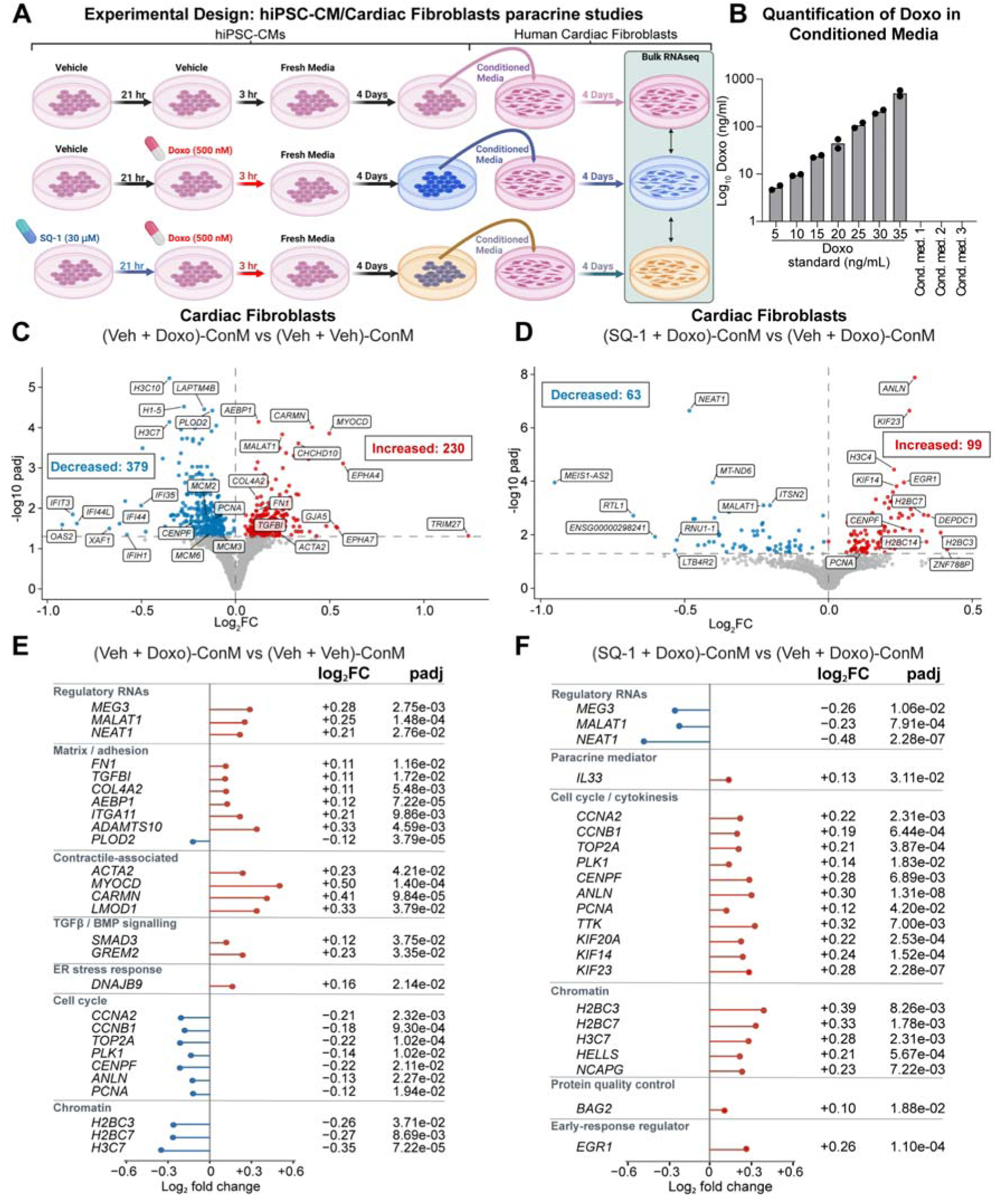
Transcriptomic profiling of human cardiac fibroblasts exposed to paracrine mediators from doxorubicin-stressed and SQ-1-primed cardiomyocytes. (A) Experimental Design (B) Liquid chromatography–mass spectrometry (LC-MS) quantification of doxorubicin hydrochloride in conditioned medium supernatants relative to calibration standards (C, D) Volcano plots outlining global differential gene expression in recipient fibroblasts (adjusted P ≤ 0.05, log_2_FC > |>0.1|). Upregulated red and downregulated blue. (E, F) Selected differentially expressed genes across targeted biological functional clusters. Doxo, doxorubicin, Veh, vehicle; ConM, conditioned medium.

Of the 609 fibroblast genes altered by doxorubicin-conditioned medium, 60 (9.9%) were significantly reversed by donor-cell SQ-1 priming **(Supplementary Figure 9)**. This subset showed a normalized expression profile, downregulating 12 previously induced genes—including *MEG3* and *MALAT1*—and upregulating 48 previously suppressed genes critical for mitosis and chromatin assembly, such as *CCNA2*, *TOP2A*, and *PLK1* (**Figure 6F**). Notably, the cardioprotective mediator *IL33* was unchanged by the doxorubicin secretome alone but was significantly induced by SQ-1 co-treatment. Because doxorubicin-conditioned medium suppressed cell-cycle pathways, the fibroblast transcriptional response was assessed for paracrine-induced senescence. However, neither *CDKN1A* (p21) nor *CDKN2A* (p16) expression was significantly increased, and no significant enrichment of the SenMayo or Fridman senescence-up panels was observed (**Supplementary Figure 10**).

### SQ-1 priming of cardiomyocytes counteracts doxorubicin-associated changes in recipient fibroblasts

Hierarchical clustering of differentially expressed genes separated the fibroblast samples according to donor cardiomyocyte treatment (**Figure 7A**). Compared to vehicle control, doxorubicin-conditioned medium suppressed E2F targets, G₂/M checkpoint, nucleosome assembly, and oxidative phosphorylation gene sets in recipient fibroblasts; conversely, SQ-1 cardiomyocyte priming significantly restored these pathways (**Figure 7B**, **Supplementary Figure 11B**). In contrast, the TNF-α/NF-κB pathway shifted in reverse, showing positive enrichment under doxorubicin conditions (NES = +1.32) and negative enrichment with SQ-1 priming (NES = −1.48) (**Figure 7B, C**). Among E2F targets, *TOP2A*, *CCNA2*, *PLK1*, and *CENPF* were downregulated by doxorubicin and rescued by donor-cell SQ-1 priming. Similarly, SQ-1 priming blunted the doxorubicin-induced expression of inflammatory leading-edge genes within the TNF-α/NF-κB pathway (**Figure 7C, D**).

**Figure 7.**
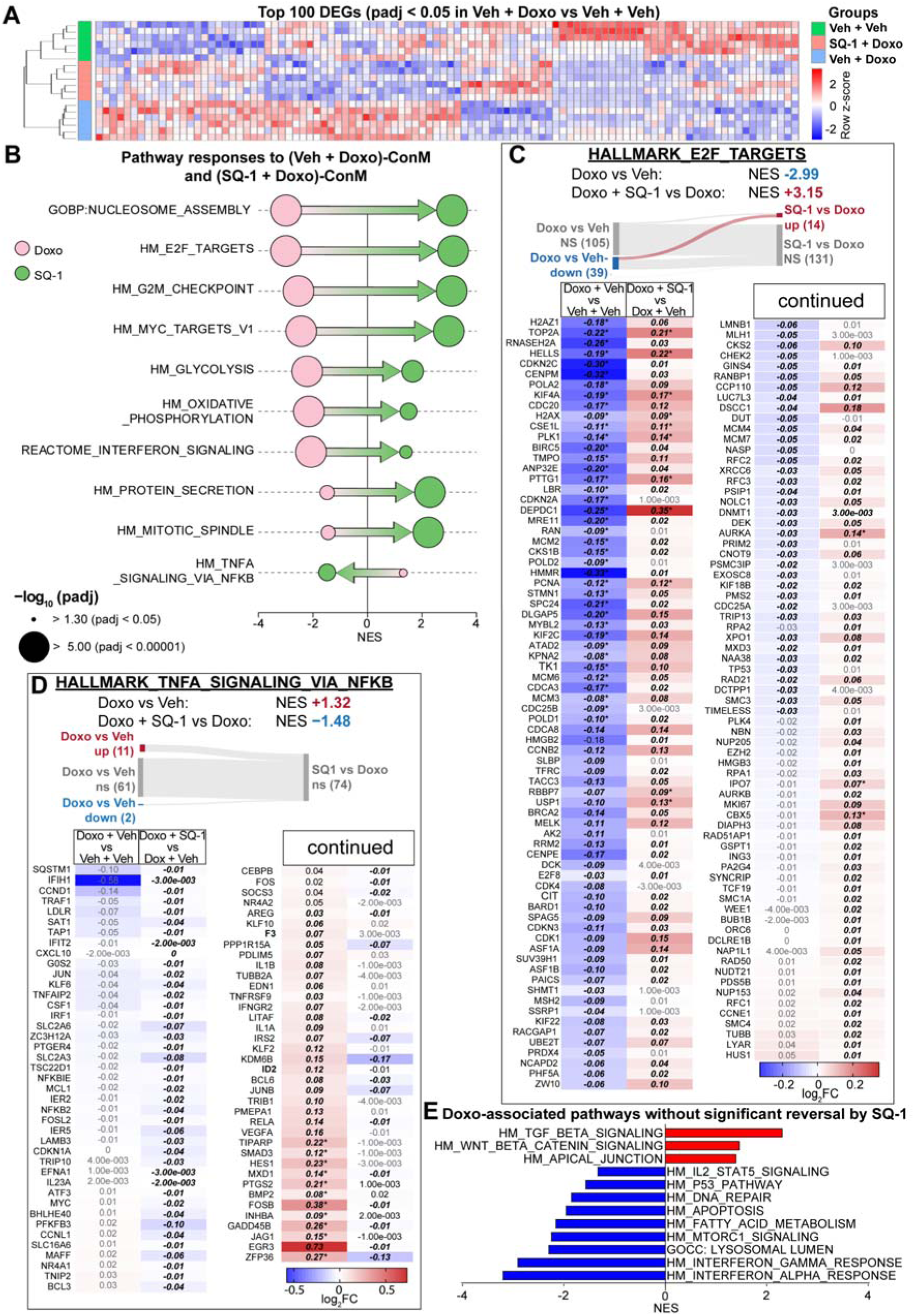
GESA of paracrine fibroblast responses across doxorubicin stress and donor-cell SQ-1 rescue. (A) Row-standardized hierarchical clustering heatmap profiling the top 100 differentially expressed genes (DEGs; padj < 0.05) in recipient human cardiac fibroblasts (B) Paired dot-plot mapping Normalized Enrichment Scores (NES) across Hallmark (HM) and Gene Ontology pathway collections for the doxorubicin secretome response (pink circles/right-pointing arrows) and the SQ-1-primed secretome response (green circles/left-pointing arrows). C and D) Gene-level dissections of GESA analysis. * padj < 0.05, leading-edge components bold, non-leading edge non-significant gray, (E) Doxorubicin-secretome-associated fibroblast pathways that escape or run counter to donor-cell SQ-1 mitigation. ConM, conditioned medium; Veh, vehicle; Doxo, doxorubicin; ns, non-significant.

Reflecting the biological selectivity observed in cardiomyocytes, specific paracrine-induced signatures in cardiac fibroblasts escaped SQ-1-mediated mitigation (**Figure 7D**). Donor SQ-1 priming failed to normalize chronic cellular stress, apoptotic cascades (including TGF-β, Wnt/β-catenin, and apical junction signaling), or metabolic reprogramming pathways (glycolysis, fatty acid metabolism, and lysosomal lumen regulation) induced by the doxorubicin secretome (**Figure 7E**). Similarly, interferon-α and -γ responses remained persistently suppressed across both conditions. Thus, target-specific autophagy activation during anthracycline exposure selectively silences distinct paracrine stress and inflammatory signals, safeguarding neighboring fibroblast cell-cycle integrity while leaving secondary cell-survival and metabolic remodeling networks unperturbed.

## Discussion

Years can separate a patient’s final dose of anthracycline chemotherapy from the clinical onset of heart failure (1). During treatment, doxorubicin induces topoisomerase IIβ-dependent DNA damage, disrupts mitochondrial function and impairs autophagic flux in cardiomyocytes (10,18). The resulting myocardial injury is clinically detectable as a rise in cardiac troponin, although concentrations are usually far below those seen in acute myocardial infarction (19). How this acute injury drives progressive cardiac remodeling years later remains poorly understood. One mechanism that could account for progressive remodeling in the absence of substantial acute cell loss is that anthracyclines accelerate myocardial ageing by inducing senescence in cardiomyocytes (20,21). Because adult human cardiomyocytes are predominantly post-mitotic, with fewer than 1% renewed annually (22), the longevity of adult cardiomyocytes confers the possibility that persistent senescence-associated signaling could contribute to ECM remodeling and immune activation after treatment (23).

We validated this hypothesis by exposing hiPSC-CMs to doxorubicin, which successfully induced a senescent phenotype. To investigate whether this cardiomyocyte senescence triggers downstream systemic effects, we cultured human cardiac fibroblasts in cardiomyocyte-conditioned medium. Recipient fibroblasts showed increased expression of ECM genes (*FN1*, *COL4A2*) and genes associated with contractile activation (*ACTA2*, *MYOCD*), alongside enrichment of TGF-β signaling and myogenesis gene sets. The increase in *AEBP1* is consistent with findings in fibroblasts from patients with dilated cardiomyopathy, where *AEBP1* silencing reduced TGF-β-induced collagen secretion (24). In human doxorubicin-induced cardiomyopathy, Guo et al. also identified an expansion of periostin-positive fibroblasts linked to cardiomyocyte-to-fibroblast TGF-β signaling (5). These observations suggest that factors released by doxorubicin-treated cardiomyocytes can induce a fibroblast transcriptional response relevant to matrix remodeling without inducing a detectable senescence response (5). Whether longer exposure would elicit a fibroblast senescence response remains to be determined.

Translating these cellular dynamics to clinical observations, Loganath et al. detected persistent myocardial fibroblast activation using [^68^Ga]FAPI-46 PET/MR at a median of 4.1 years following anthracycline treatment. Higher tracer uptake correlated with a greater indexed extracellular volume and a lower LVEF, with median uptake remaining largely unchanged on repeat imaging 13 months later (25). Taken together, our conditioned-medium findings raise the compelling possibility that SASP signaling from doxorubicin-injured cardiomyocytes drives and sustains this chronic, persistent fibroblast response.

In mice, fasting prior to doxorubicin dosing attenuated acute LVEF decline and mitigated myocardial fibrosis via autophagy upregulation (26). Coupled with evidence that doxorubicin causes mitochondrial damage and impairs lysosomal clearance (10,27), this provided the rationale for evaluating SQ-1, a p62-directed selective autophagy activator known to reduce dermal fibroblast senescence (7). Here, SQ-1 treatment during doxorubicin exposure blunted delayed senescence and inflammatory responses in human cardiomyocytes, partially suppressing their detrimental paracrine effects on cardiac fibroblasts. Thus, cardiomyocyte senescence drives post-anthracycline remodeling, and peri-exposure autophagy activation can modify both the persistent cardiomyocyte stress response and its downstream myocardial effects. This role for senescence in shaping the tissue environment is supported by human myocardium studies, where high senescence scores associate with fibroinflammatory profiles and elevated myeloid fractions (28).

Standard biomarkers like troponins and natriuretic peptides show mixed performance in predicting late-onset cardiac dysfunction; hence, deciphering anthracycline toxicity mechanisms is essential to identify higher-performing markers (19,29) in line with the 2022 ESC guidelines (30). Our findings suggest that markers of sustained cellular senescence, specifically GDF-15, fulfil this role. Crucially, our mechanistic data complement the clinical observations of Wilcox et al. (17), who showed that early increases in circulating GDF-15 associated with LVEF decline and worsening longitudinal strain over 36 months in a 366-patient cohort. While their study established the prognostic value of GDF-15, its cellular origin remained unclear. Here this gap is partly addressed; showing that GDF-15 rises in doxorubicin-exposed cardiomyocyte-conditioned medium and is attenuated by SQ-1 priming, identifying senescent cardiomyocytes as a source. Consequently, as demonstrated in this study, a comprehensive characterization of the cardiomyocyte SASP offers dual clinical utility. It uncovers novel, druggable therapeutic targets to prevent progressive tissue remodeling, while our specific datasets from doxorubicin-treated cells and paracrine signaling pathways provide a rich screening matrix to develop entirely new, early-stage biomarkers. Ultimately, this dual approach establishes a mechanistically grounded biomarker reservoir capable of predicting late-onset anthracycline cardiotoxicity long before structural failure manifests.

## Study Limitations

Mechanisms linking cardiomyocyte senescence to fibroblast activation should be validated *in vivo*. Short-term cell viability assays indicated that SQ-1 does not compromise doxorubicin’s antitumor efficacy in MCF-7 cells, long-term, repeated-dose studies in tumor-bearing animal models are required.

## Conclusions

Brief doxorubicin exposure induces a persistent senescence-associated response in human cardiomyocytes, driving a paracrine pro-fibrotic transcriptional shift in cardiac fibroblasts. SQ-1 priming during chemotherapy exposure attenuates cardiomyocyte senescence profile and blunts paracrine fibroblast activation. These findings identify a critical therapeutic approach to modify persistent cardiomyocyte-fibroblast stress signaling and prevent long-term cardiotoxicity.

## Clinical Perspectives

## Competency in Medical Knowledge

In human cell models, brief doxorubicin exposure elicited a persistent senescence-associated response in cardiomyocytes. Because this response was modifiable by an intervention given at the time of exposure, the chemotherapy period may offer a window for limiting later remodeling. Unlike most cardiac injury, anthracycline exposure is scheduled and predictable, so prophylaxis can potentially be timed to it.

## Translational Outlook

Studies in tumor-bearing models should determine whether SQ-1 priming limits myocardial fibrosis and preserves ventricular function while maintaining doxorubicin’s antitumor activity. Longitudinal patient studies should assess whether circulating GDF-15 adds prognostic information beyond established biomarkers and cardiac imaging.

## Data availability

Bulk RNA sequencing differential gene expression data is available at https://doi.org/10.6084/m9.figshare.35204845. All data including scripts to generate analyses and selected visualization is available from the corresponding author upon reasonable request.

## Author contributions

**Conceptualization**: LKB, GDR, STC, VIK. **Methodology**: LKB, GDR, STC, VIK. **Software**: LKB, LW, MCE. **Validation**: LKB, RR, MTH, GM, EF, JP. **Formal analysis**: LKB, MG, GDR. **Investigation**: LKB, MG, XMS. **Resources**: VIK, MG, JG, MM. **Writing – Original Draft**: LKB, GDR. **Writing – Review and Editing**: LKB, GDR, VIK, DA, STC, LM, IS, SW. **Visualization**: LKB, GDR. **Supervision**: GDR, JG, MM, VIK. **Project Administration**: LKB, GDR. **Funding Acquisition**: LKB, JG, RM, DA, GDR.

## Acknowledgements

The authors thank Veronika Boczonadi, James Grimshaw and George Merces of the Newcastle University Bioimaging Unit for their support & assistance in this work

## Abbreviations list

Doxo: Doxorubicin
ECM: Extracellular matrix
ESC: European Society of Cardiology
GDF-15: Growth differentiation factor 15
LVEF: Left ventricular ejection fraction
SASP: Senescence-associated secretory phenotype
Veh: Vehicle

