## Supplementary Figures for "The p62-Targeting Compound SQ-1 Attenuates Doxorubicin-Induced Cardiomyocyte Stress and Alters Paracrine Signaling to Cardiac Fibroblasts"

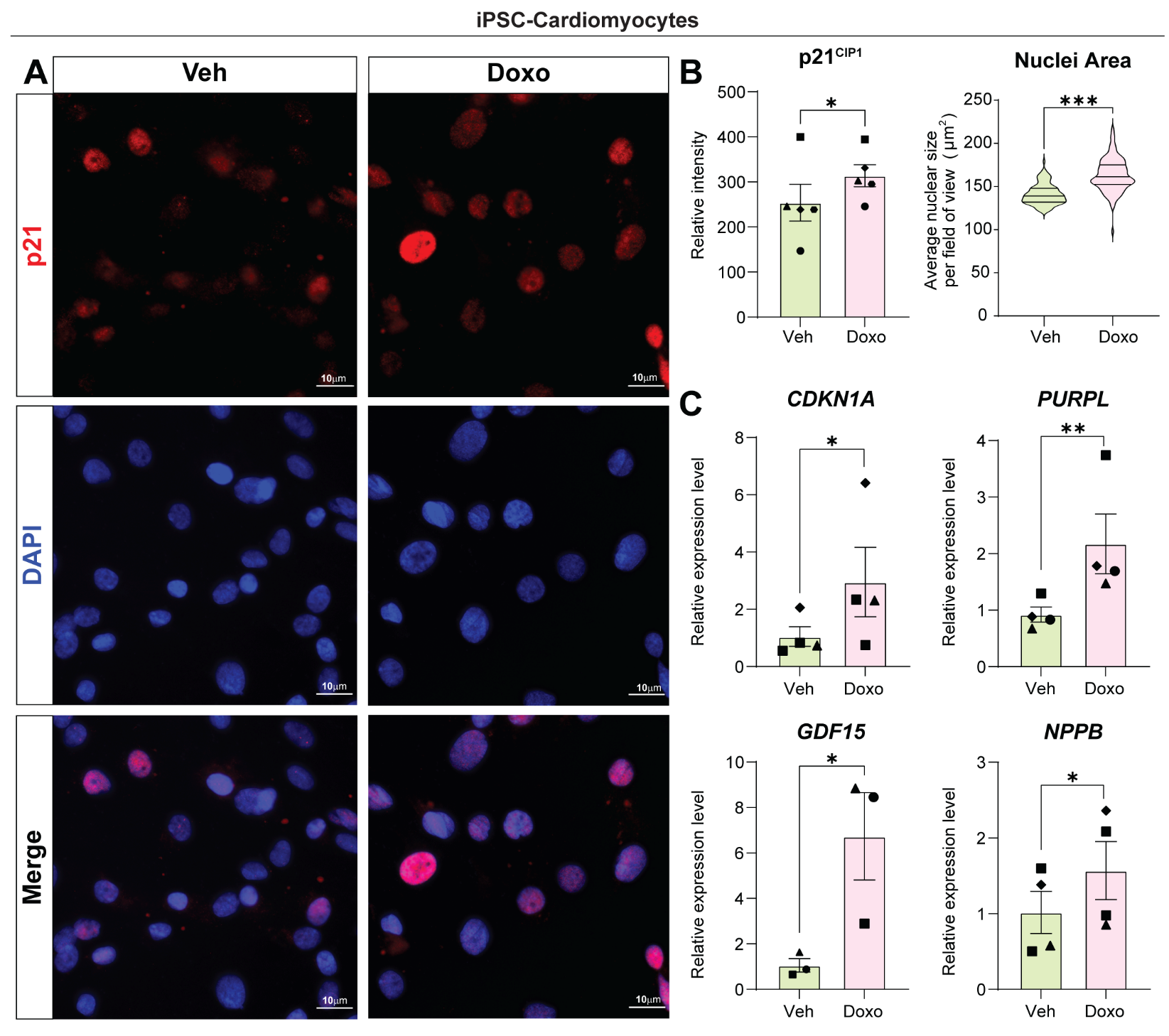
**Supplementary Figure 1 | Validation of doxorubicin-induced stress and senescence-associated responses in human iPSC-derived cardiomyocytes.** Human induced pluripotent stem cell-derived cardiomyocytes were analysed 10 days after a 3-hour exposure to vehicle (Veh) or 500 nM doxorubicin (Doxo). (A) Representative immunofluorescence images showing p21 (red), DAPI-stained nuclei (blue) and merged channels. Scale bars, 10 µm. (B) Quantification of nuclear p21 fluorescence intensity and nuclear area. For each outcome, measurements from 20 fields per condition were averaged within each independent experiment. Paired *t*-tests were performed on the experiment-level averages (*n* = 5 independent experiments). (C) Relative expression of *CDKN1A*, *PURPL*, *GDF15* and *NPPB* measured by quantitative reverse-transcription PCR. Bar graphs show mean ± SEM. Treatment groups were compared using paired *t*-tests (*n* = 3-4 independent experiments). **P* < 0.05, ***P* < 0.01, ****P* < 0.001.

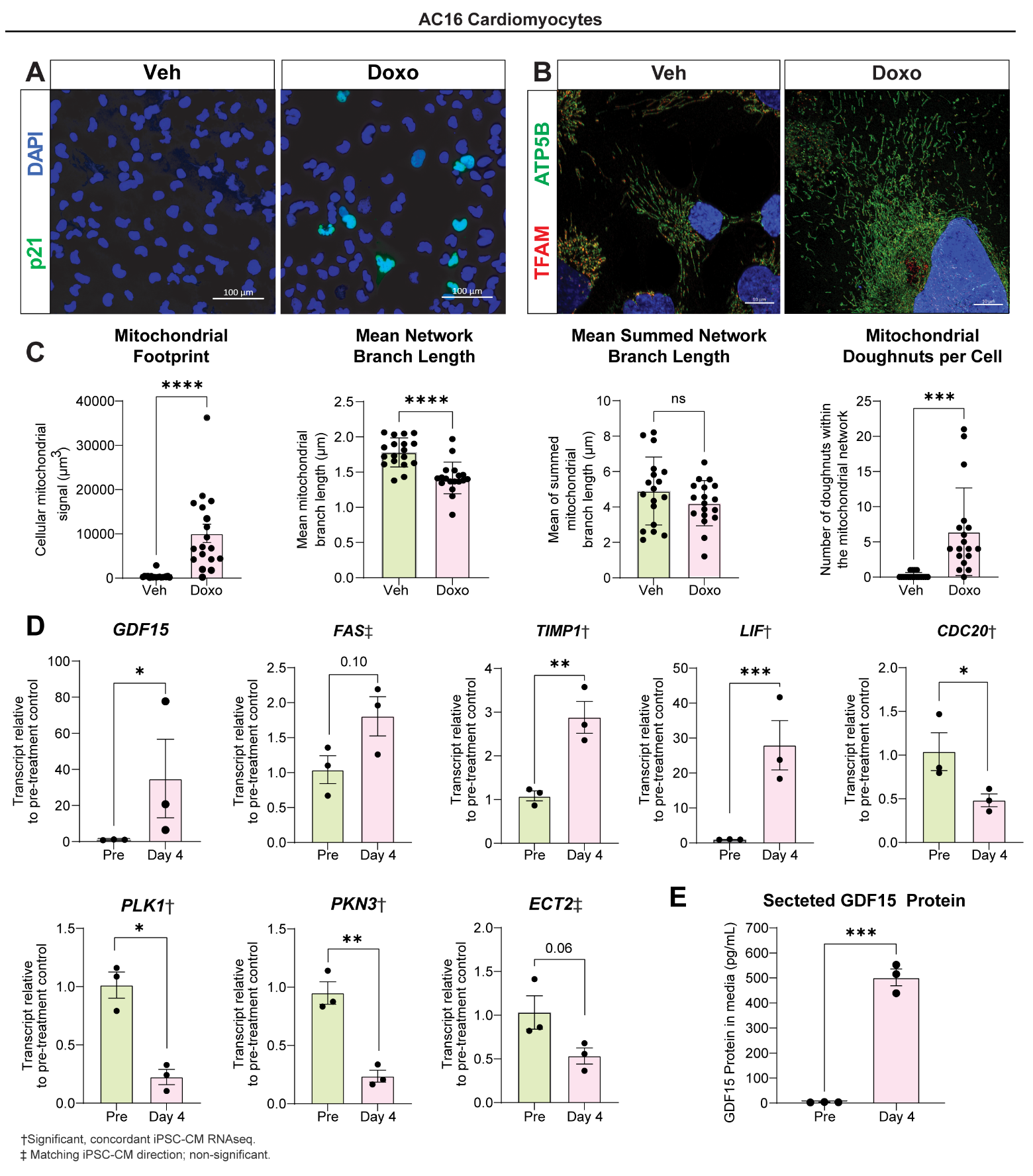
**Figure 2 | Targeted validation of iPSC-CM transcriptomic findings in AC16 cardiomyocytes.** **(A)** Representative immunofluorescence images of p21 (green) and DAPI-stained nuclei (blue) in AC16 cells 10 days after vehicle or doxorubicin exposure. Scale bars, 100 µm. **(B)** Representative images of mitochondrial networks at day 10, labelled for ATP5B (green), TFAM (red) and DAPI (blue). Scale bars as indicated. **(C)** Quantification of mitochondrial footprint, mean network branch length, mean summed network branch length and the number of ring-shaped mitochondria (doughnuts) per cell at day 10. Data are mean ± SEM, *n* = 18 regions of interest per group. Comparisons used Student’s unpaired *t*-test. **(D)** Targeted qRT-PCR analysis of *GDF15*, *FAS*, *TIMP1*, *LIF*, *CDC20*, *PLK1*, *PKN3* and *ECT2* before treatment (Pre) and 4 days after doxorubicin exposure (Day 4). The earlier time point was selected to minimise potential dilution of the transcriptional response by proliferating AC16 cells. † indicates a statistically significant change concordant in direction with the iPSC-CM RNA-sequencing results. ‡ indicates a directionally concordant change that did not reach statistical significance. Exact *P* values are shown for these comparisons. **(E)** GDF-15 protein concentration in culture medium before treatment and 4 days after doxorubicin exposure. Data in D and E are mean ± SEM from three independent experiments. Comparisons used Student’s unpaired *t*-test. * *P* < 0.05, ** *P* < 0.01, *** *P* < 0.001, **** *P* < 0.0001. ns, not significant. Veh, vehicle. Doxo, doxorubicin

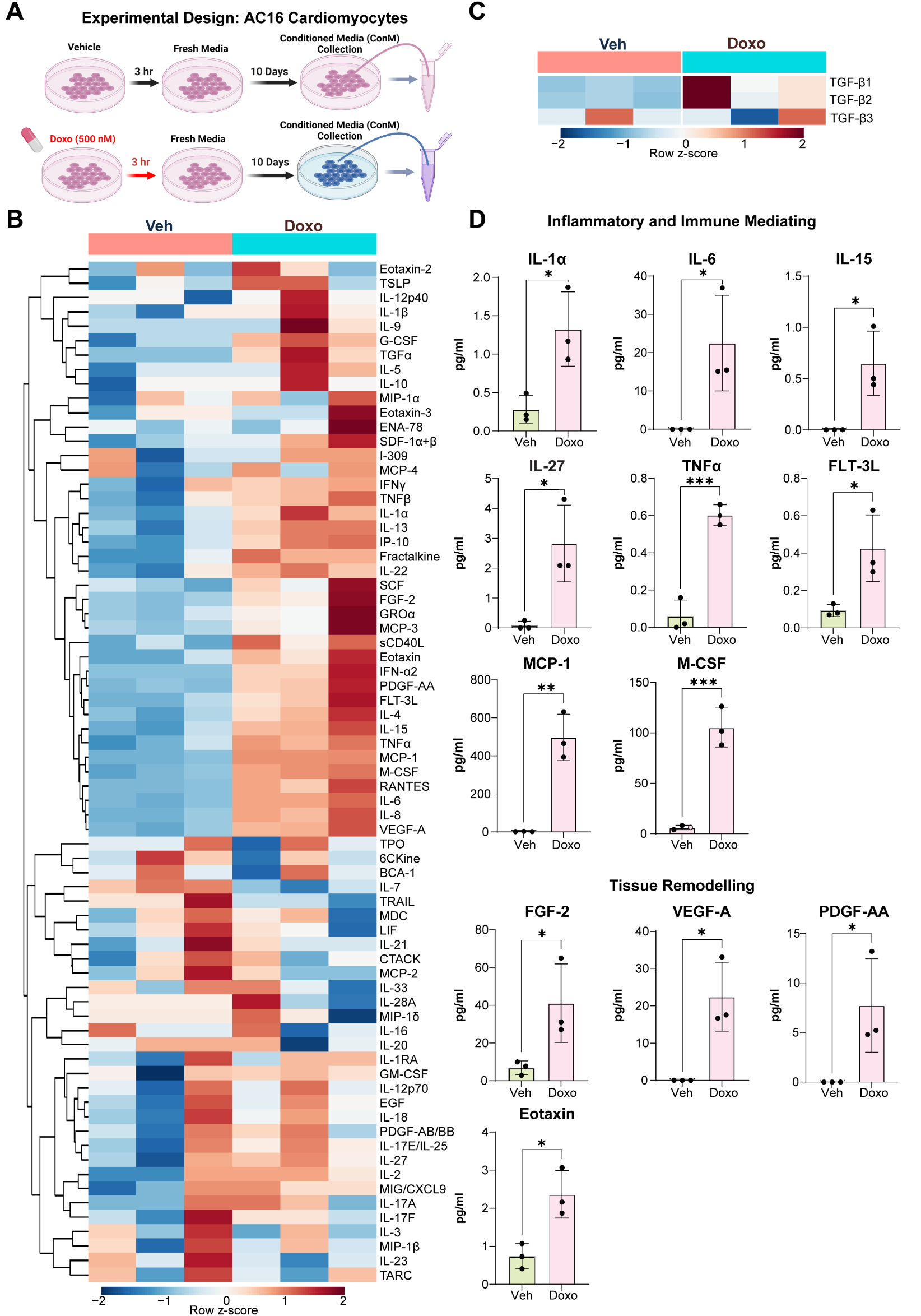

**Figure 3 | Secretory profile of AC16 cardiomyocytes following transient doxorubicin exposure.** (A) Experimental design. AC16 cells were exposed to vehicle or 500 nM doxorubicin for 3 hours. The treatment medium was replaced with fresh medium, and conditioned medium was collected 10 days later. (B) Row-standardised heatmap of fluorescence intensity (FI) for all 71 analytes in the multiplex cytokine panel. Analytes were hierarchically clustered by their FI profiles. (C) Row-standardised FI heatmap for TGF-β1, TGF-β2 and TGF-β3. In B and C, each column represents an individual conditioned-medium sample, and mean FI values for each analyte were converted to row-wise *z*-scores across samples. (D) Assay-derived concentrations (pg/mL) of selected proteins associated with inflammatory and immune signalling (IL-1α, IL-6, IL-15, IL-27, TNF-α, FLT-3L, MCP-1 and M-CSF) and tissue remodelling (FGF-2, VEGF-A, PDGF-AA and eotaxin). Bars show mean ± SEM, with individual values overlaid (*n* = 3 per group). Comparisons used Student’s unpaired *t*-tests. * *P* < 0.05, ** *P* < 0.01, *** *P* < 0.001. Veh, vehicle. Doxo, doxorubicin.

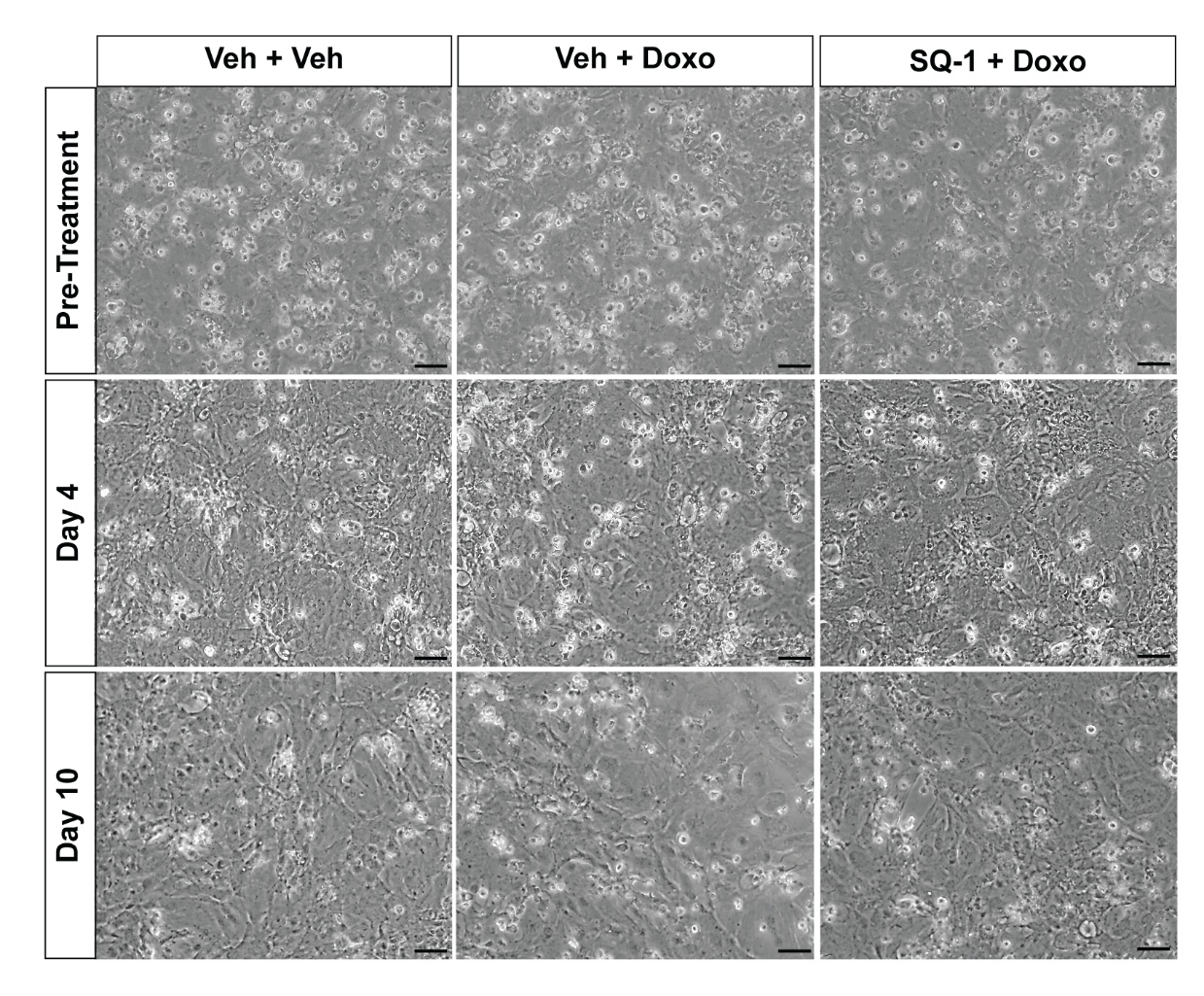

Supplementary Figure 4 | **Morphology of iPSC-derived cardiomyocytes following doxorubicin exposure with or without SQ-1 pretreatment.** Representative transmitted-light images of iPSC-derived cardiomyocytes treated with vehicle followed by vehicle (Veh + Veh), vehicle followed by doxorubicin (Veh + DOX), or SQ-1 followed by doxorubicin (SQ-1 + DOX). Cells were pretreated with SQ-1 (30 µM) for 21 hours) or vehicle before exposure to doxorubicin (500 nM, 3 h) or vehicle, followed by replacement with fresh medium. Images were acquired before treatment and at days 4 and 10 after doxorubicin or vehicle exposure. Scale bars, 100 µm.

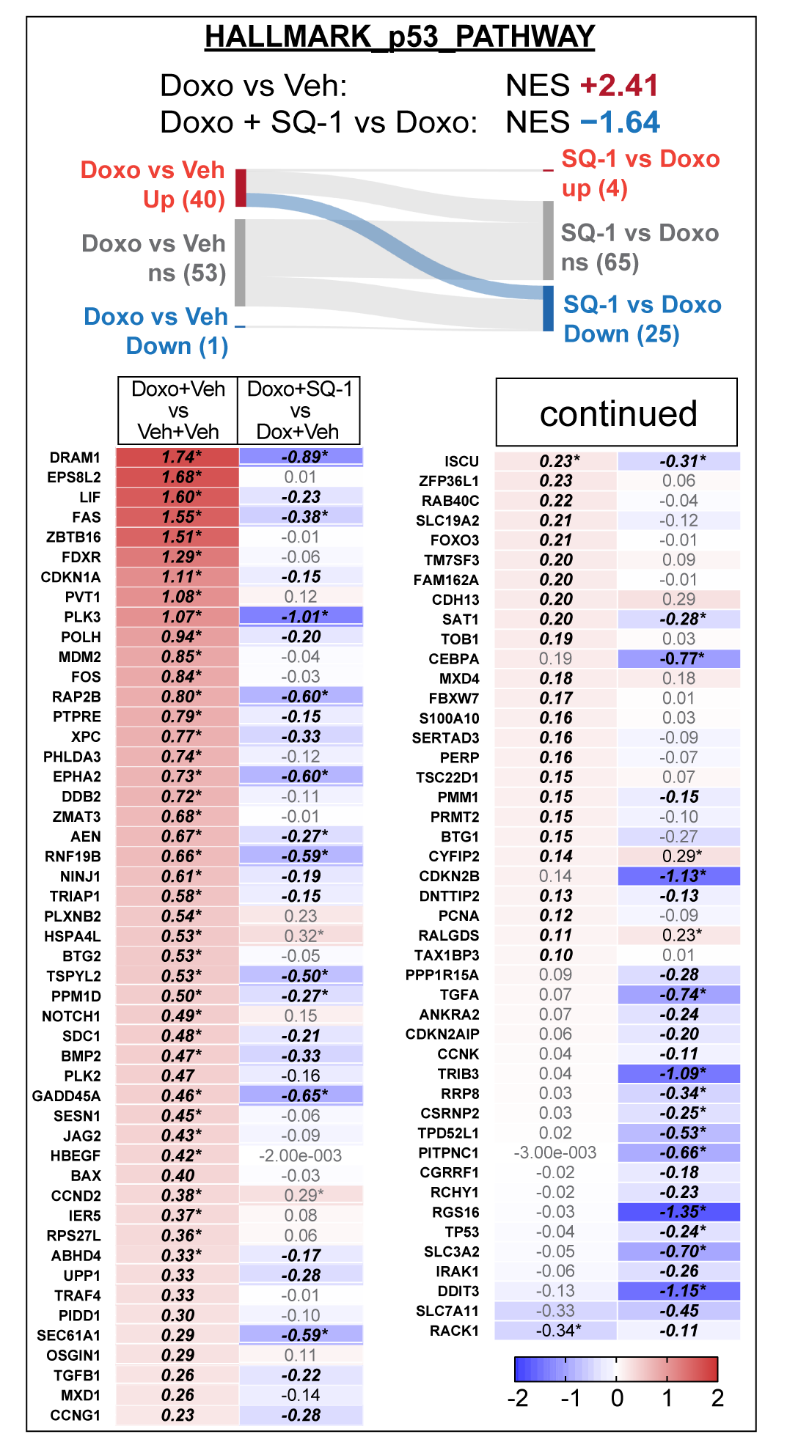

**Supplementary Figure 5 | SQ-1 attenuates the doxorubicin-associated p53 transcriptional response in iPSC-derived cardiomyocytes.** Gene set enrichment analysis (GSEA) showed positive enrichment of the Hallmark p53 pathway in doxorubicin-treated cells compared with vehicle controls (normalised enrichment score [NES] = +2.41) and negative enrichment in SQ-1-pretreated, doxorubicin-exposed cells compared with cells exposed to doxorubicin alone (NES = −1.64). The Sankey diagram and heatmaps show the 94 genes that contributed to the leading edge in either comparison. Sankey nodes group genes by differential expression in each comparison (For brevity, Sankey labels use “Doxo vs Veh” for “Veh + Doxo vs Veh + Veh” and “SQ-1 vs Doxo” for “SQ-1 + Doxo vs Veh + Doxo”) Red indicates significantly increased expression, blue indicates significantly decreased expression and grey indicates no significant change (ns). Significance was defined as a gene-level adjusted *P* < 0.05, with no minimum fold-change threshold. Node labels show gene counts, and ribbon widths are proportional to the number of genes linking categories across comparisons. Heatmap cells show log₂ fold changes, with red indicating increased expression and blue indicating decreased expression. Genes are ordered by decreasing log₂ fold change for doxorubicin versus vehicle, with the list continuing in the right-hand block. Bold values indicate leading-edge membership in the corresponding comparison. Asterisks indicate gene-level adjusted *P* < 0.05. Veh, vehicle. Doxo, doxorubicin.

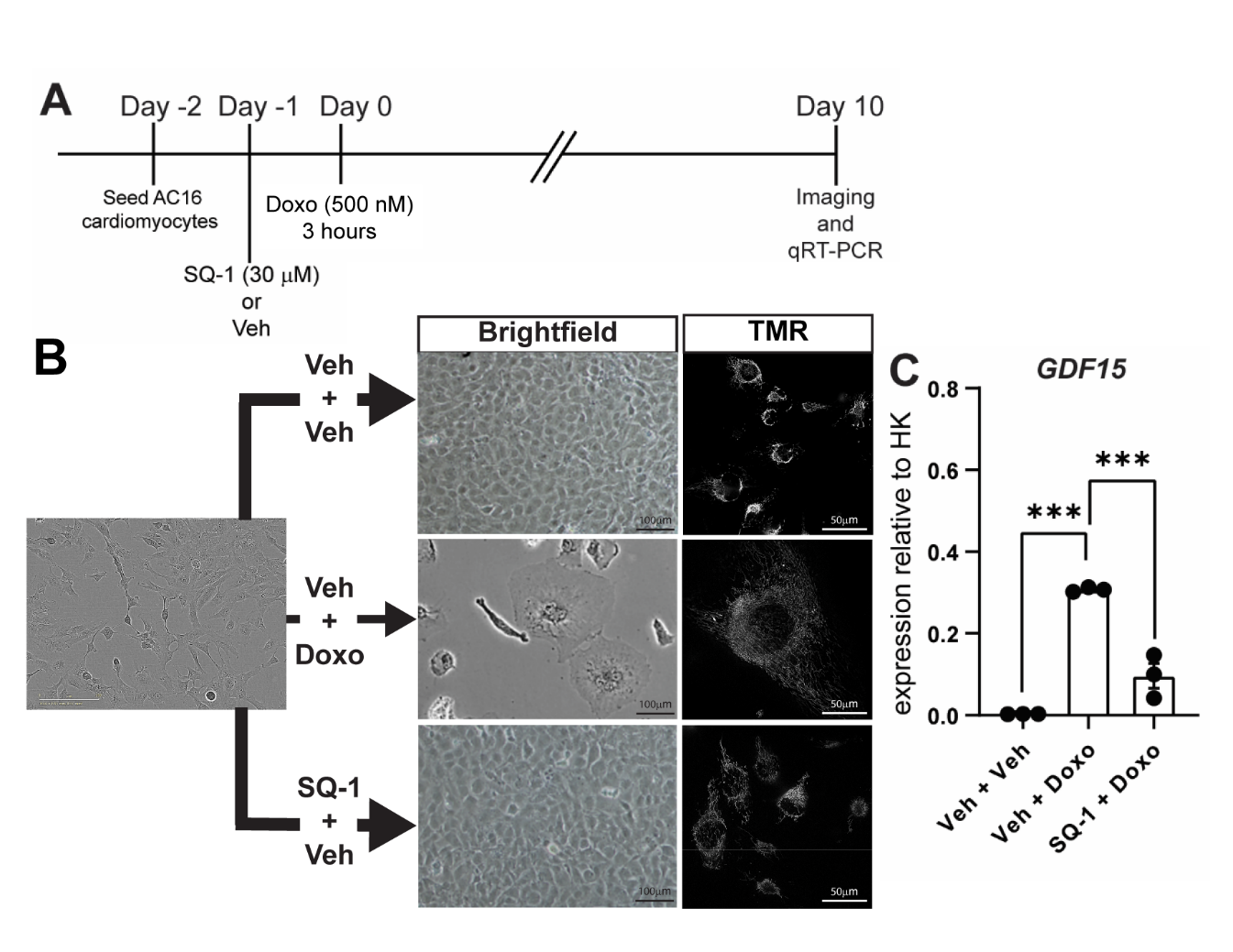

**Supplementary Figure 6 | Effects of SQ-1 pretreatment on AC16 cell morphology and *GDF15* expression following doxorubicin exposure.** **(A)** Experimental timeline. AC16 cells were seeded on day −2 and pretreated with SQ-1 (30 µM) or vehicle on day −1. On day 0, cells were exposed to doxorubicin (500 nM) or vehicle for 3 h. Imaging and quantitative reverse-transcription PCR (qRT-PCR) were performed on day 10. **(B)** Representative brightfield image of AC16 cells on day 0 (left) and representative brightfield and tetramethylrhodamine (TMR) fluorescence images on day 10 (right) for the indicated treatment groups. Scale bars are 100 µm for brightfield images and 50 µm for fluorescence images. **(C)** Relative *GDF15* mRNA expression on day 10, measured by qRT-PCR and normalised to housekeeping gene (HK) expression. Points represent independent biological replicates (*n* = 3 per group), and bars show mean ± SEM. Data were analysed by one-way ANOVA. Brackets indicate the comparisons shown. *** *P* < 0.001. Veh, vehicle. Doxo, doxorubicin.

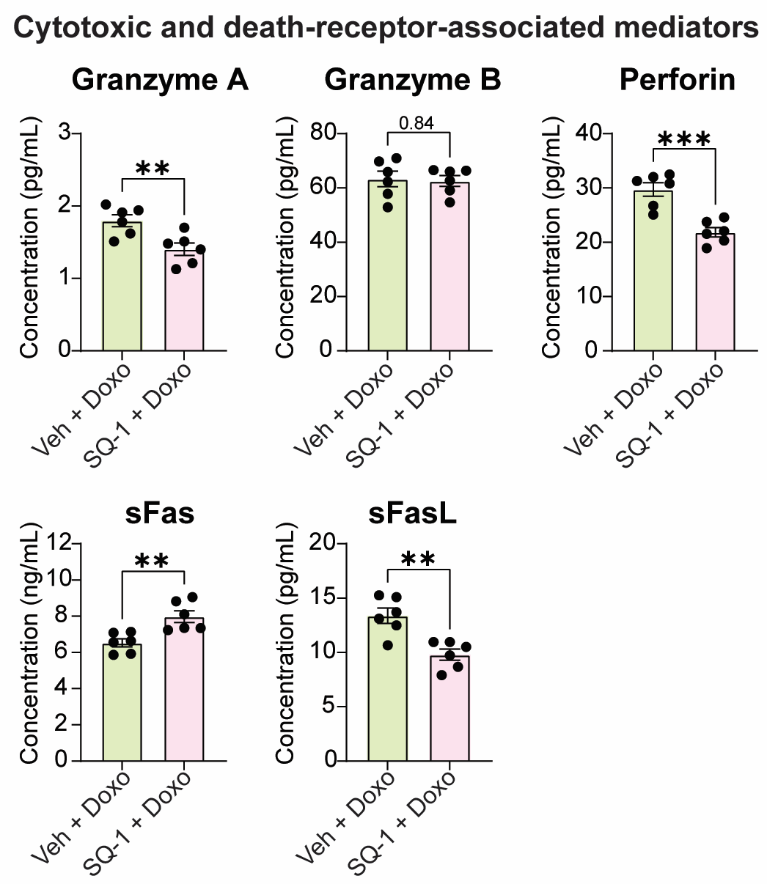

Supplementary Figure 7 **| Effect of SQ1 cytotoxic and death-receptor-associated mediators following DOX treatment.** Multiplex analysis of granzyme A, granzyme B, perforin, soluble Fas (sFas) and soluble Fas ligand (sFasL) in samples from iPSC-derived cardiomyocytes treated with vehicle plus doxorubicin (Veh + Doxo) or SQ-1 plus doxorubicin (SQ-1 + Doxo). Concentrations are expressed in ng/mL for granzyme A and sFas, and pg/mL for the remaining mediators. Bars show mean ± SEM, with dots representing individual samples (n = 6 per group). Comparisons were performed using two-tailed, unpaired t-tests. **P < 0.01, ***P < 0.001; the exact unadjusted P value is shown for granzyme B.

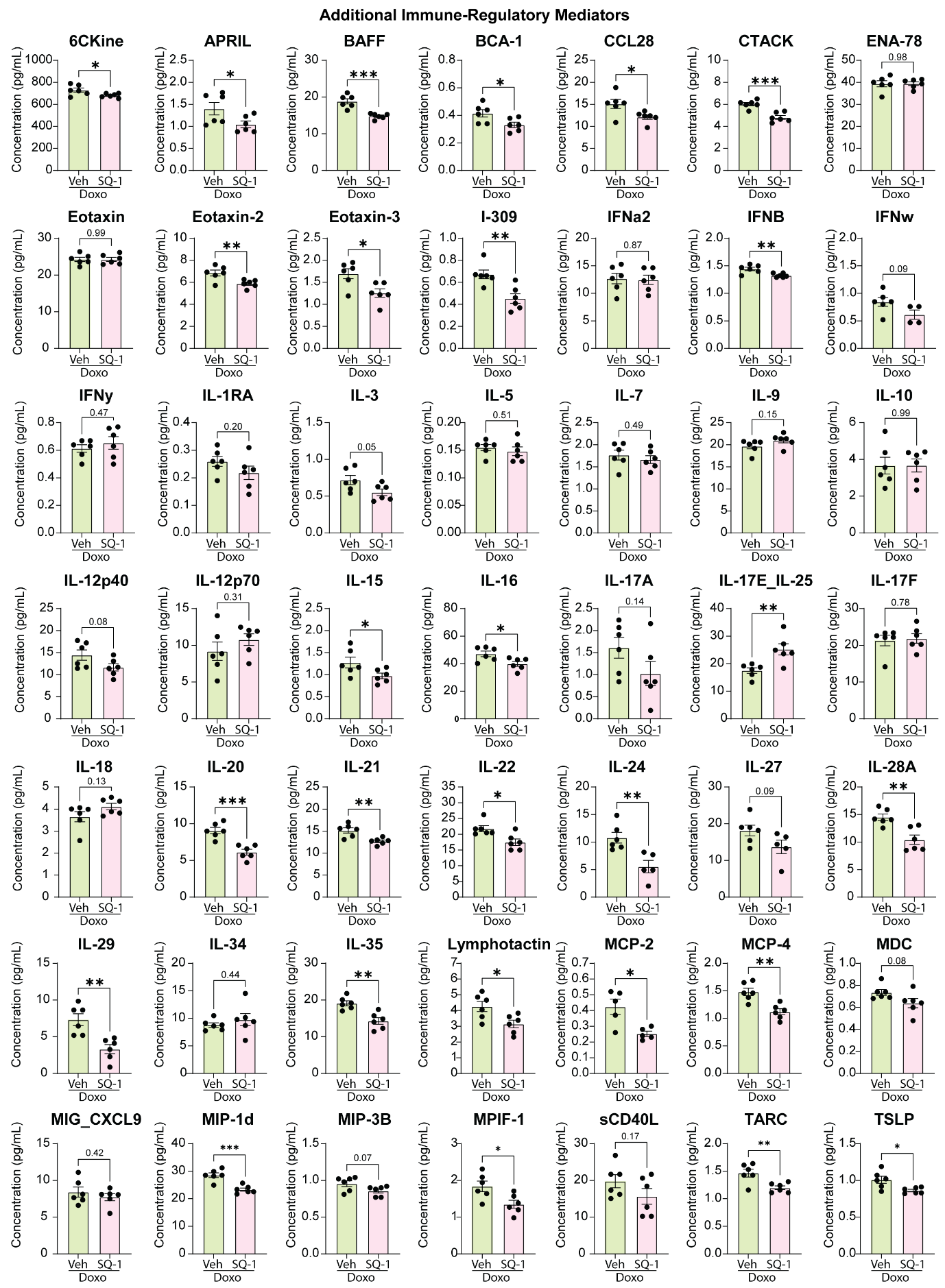

Supplementary Figure 8 **| Effect of SQ-1 on additional immune-regulatory mediators in doxorubicin-exposed iPSC-derived cardiomyocytes.** The indicated mediators were quantified by multiplex cytokine assay in samples from hiPSCl-derived cardiomyocytes pretreated with vehicle or SQ-1 and subsequently exposed to doxorubicin. Concentrations are expressed in pg/mL. Bars show mean ± SEM, and dots represent individual samples (*n* = 6 per group). Groups were compared separately for each analyte using two-tailed, unpaired *t*-tests. Unadjusted *P* values are shown numerically where indicated. * *P* < 0.05, ** *P* < 0.01, *** *P* < 0.001. Veh, vehicle pretreatment. SQ-1, SQ-1 pretreatment. Doxo, doxorubicin exposure in both groups.

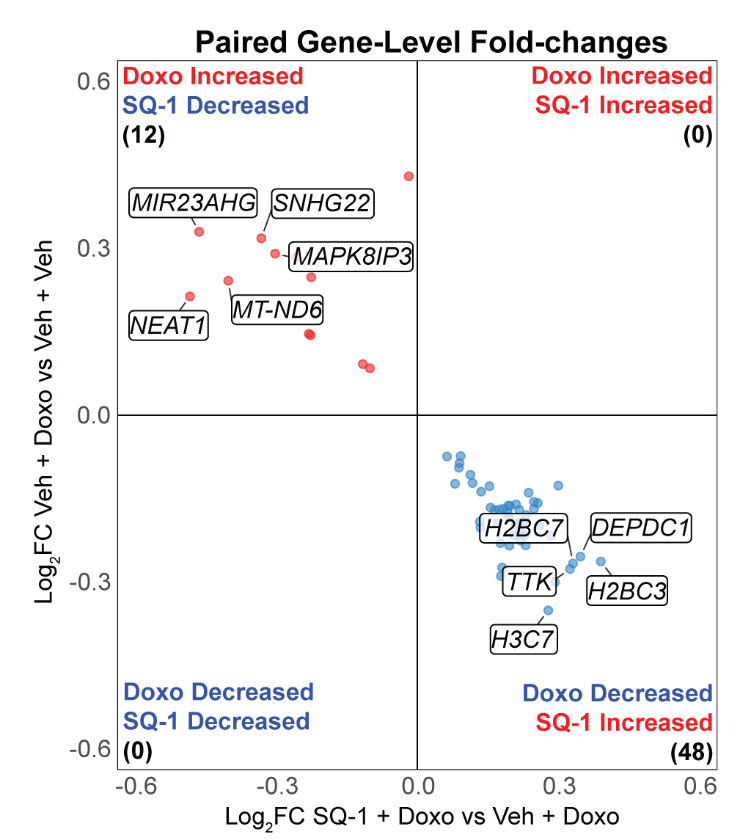

Supplementary Figure 9 | **SQ-1 treatment of cardiomyocytes opposes conditioned medium-induced transcriptional changes in fibroblasts.** Scatter plot showing gene-level log₂ fold changes in fibroblasts exposed to conditioned medium from DOX-treated versus vehicle-treated iPSC-derived cardiomyocytes (y-axis), plotted against changes induced by conditioned medium from SQ-1 + DOX-treated versus vehicle + DOX-treated cardiomyocytes (x-axis). Each point represents a gene significantly differentially expressed in both comparisons. Orange points indicate genes increased by DOX-conditioned medium and decreased in the SQ-1 comparison (12 genes); blue points indicate genes decreased by DOX-conditioned medium and increased in the SQ-1 comparison (48 genes). All 60 shared differentially expressed genes changed in opposing directions. Black lines indicate zero log₂ fold change, numbers denote gene counts within each quadrant, and selected genes are labelled.

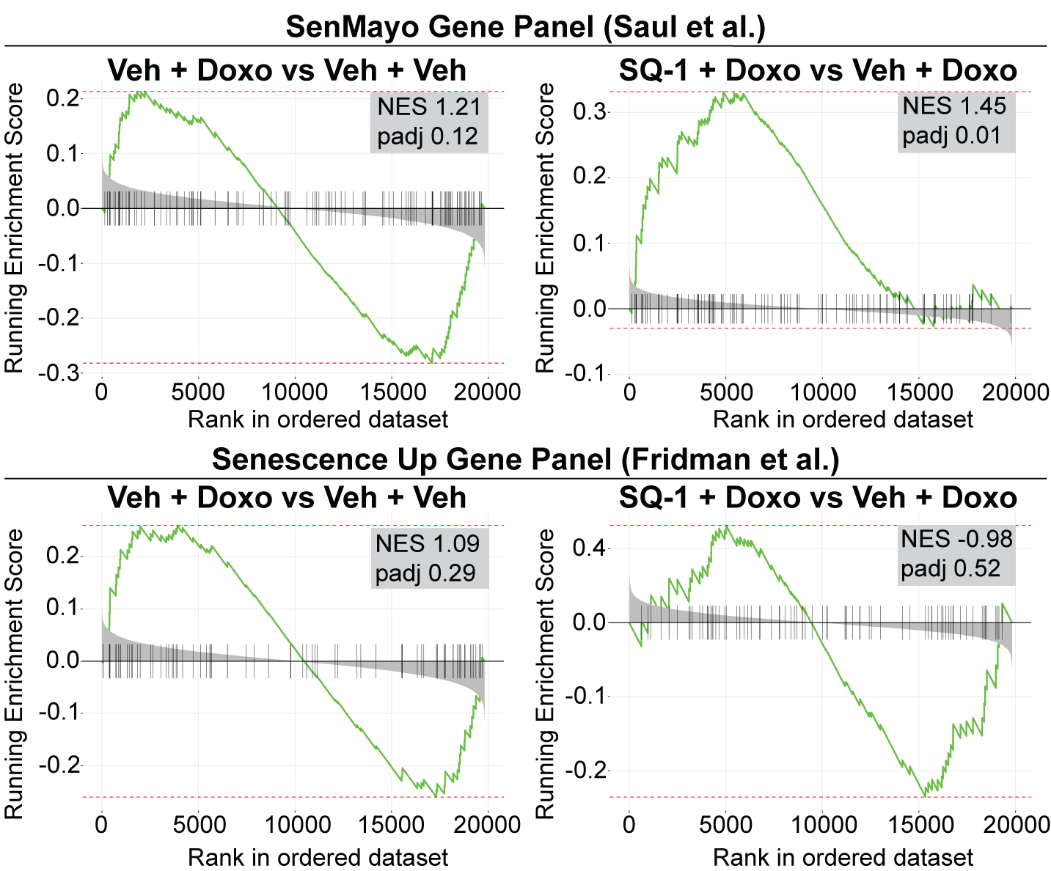

**Supplementary Figure 10 | Senescence-associated gene set enrichment in cardiac fibroblasts exposed to cardiomyocyte-conditioned medium.** Gene set enrichment analysis (GSEA) of fibroblast RNA-sequencing data was performed using the SenMayo gene set (Saul et al., top) and the set of genes upregulated in senescence reported by Fridman et al. (bottom). Treatment labels refer to the iPSC-derived cardiomyocytes that supplied the conditioned medium. The left panels compare fibroblasts receiving medium from doxorubicin-exposed cardiomyocytes (Veh + Doxo) with those receiving medium from vehicle-treated cardiomyocytes (Veh + Veh). The right panels compare fibroblasts receiving medium from SQ-1-pretreated, doxorubicin-exposed cardiomyocytes (SQ-1 + Doxo) with those receiving medium from cardiomyocytes exposed to doxorubicin alone (Veh + Doxo). Green curves show the running enrichment score, and vertical ticks mark the positions of gene set members in the ranked fibroblast transcriptome. Neither gene set reached statistical significance in the Veh + Doxo versus Veh + Veh comparison. In the SQ-1 + Doxo versus Veh + Doxo comparison, SenMayo was positively enriched (NES = 1.45, adjusted *P* = 0.01), while the Fridman gene set did not reach statistical significance (NES = −0.98, adjusted *P* = 0.52). NES, normalised enrichment score. padj, adjusted *P* value. Veh, vehicle. Doxo, doxorubicin.

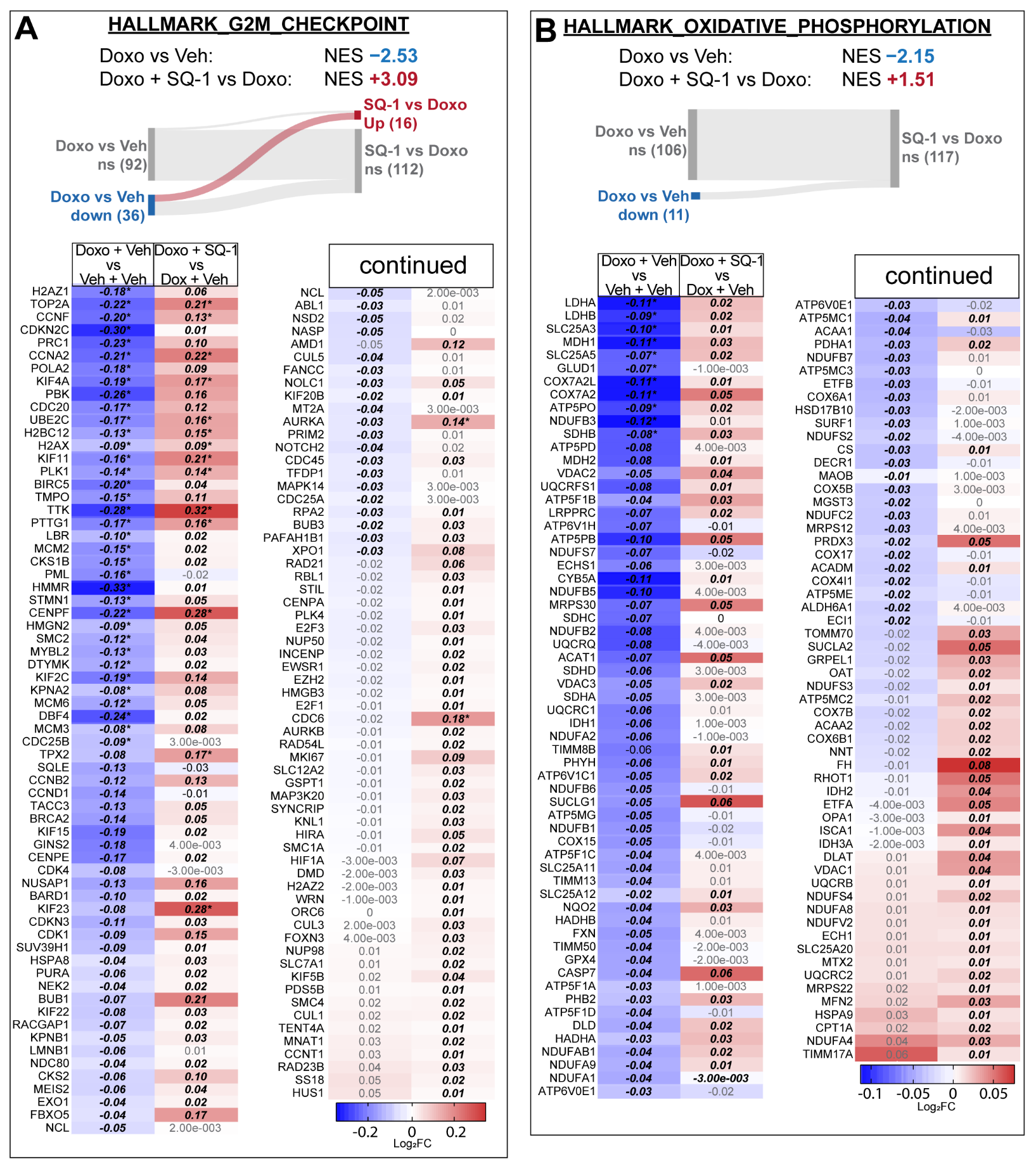
**Supplementary Figure 11 | SQ-1 pretreatment of cardiomyocytes opposes negative enrichment of G₂/M checkpoint and oxidative phosphorylation gene sets in recipient cardiac fibroblasts.** Gene set enrichment analysis (GSEA) of fibroblast RNA-sequencing data was performed for the (A) Hallmark G₂/M checkpoint and (B) Hallmark oxidative phosphorylation gene sets. Treatment labels refer to the iPSC-derived cardiomyocytes that supplied the conditioned medium. Both gene sets were negatively enriched in fibroblasts exposed to conditioned medium from doxorubicin-treated versus vehicle-treated cardiomyocytes (Veh + Doxo vs Veh + Veh) and positively enriched in fibroblasts exposed to conditioned medium from SQ-1-pretreated, doxorubicin-treated cardiomyocytes versus doxorubicin-treated controls (SQ-1 + Doxo vs Veh + Doxo). Normalised enrichment scores (NES) for the two comparisons were −2.53 and +3.09 for the G₂/M checkpoint and −2.15 and +1.51 for oxidative phosphorylation, respectively. Sankey diagrams show differential expression status across the two comparisons for genes in the leading edge of either comparison (For brevity, Sankey labels use “Doxo vs Veh” for “Veh + Doxo vs Veh + Veh” and “SQ-1 vs Doxo” for “SQ-1 + Doxo vs Veh + Doxo”)**.** Red indicates significantly increased expression, blue indicates significantly decreased expression and grey indicates no significant change (ns). Node labels show gene counts, and ribbon widths are proportional to the number of genes linking categories. Genes without a reported adjusted *P* value are indicated separately. Heatmaps show gene-level log₂ fold changes, with blue indicating decreased expression and red indicating increased expression. Bold values indicate leading-edge membership in the corresponding comparison, and asterisks indicate gene-level adjusted *P* < 0.05. Veh, vehicle. Doxo, doxorubicin.
