## Supplementary Methods for "The p62-Targeting Compound SQ-1 Attenuates Doxorubicin-Induced Cardiomyocyte Stress and Alters Paracrine Signaling to Cardiac Fibroblasts"

### **Cell models and treatment**

hiPSC-CMs received 500 nM doxorubicin (Sigma D1515) or matched vehicle for 3 h, followed by an HBSS wash and fresh maintenance medium. RNA and the initial hiPSC-CM validation measurements were collected 10 days later. In the SQ-1 experiment, cells received 30 µM STOCK1N-57534 (“SQ-1”; InterBioScreen) or equivalent concentration v/v% of DMSO vehicle for 21 h before doxorubicin or its vehicle equivalent was added for a further 3 h. Early LC3/p62 imaging immediately followed the exposure; later measurements were made at the times specified in the legends. AC16 cells received transient doxorubicin exposure for 3 h, with transcript-level validation at day 4 and mitochondrial imaging at day 10. In the active/inactive analogue comparison, SQ-1 or STOCK1N-58141 was administered before doxorubicin, and morphological and transcript measurements were obtained at day 10. A structurally related STOCK1N-58141 was validated as a negative control for SQ-1 activity in our previous study (REF 12, Panek et al.). MCF-7 breast cancer cells (ATCC HTB-22) were pretreated with SQ-1 (3 nM–30 µM) or matched DMSO vehicle for 24 h. Cells were then washed and exposed to 1 µM doxorubicin for 48 h. Viability was assessed using a 490 nm absorbance-based tetrazolium salt assay (MTS G1111, Promega with PMS reagent P9625, Sigma-Aldrich) and expressed as a percentage of the DMSO vehicle control. Specific details of standard cell culture conditions can be found in **Supplementary Table 1**.

### **Conditioned medium exposure**

Medium conditioned by hiPSC-CMs between days 2 and 4 after exposure was clarified at 5,000 × *g* for 10 min and transferred to human cardiac fibroblasts. Recipient cells were cultured for 4 days, with medium replacement after 2 days, before RNA collection. Secreted GDF-15 protein was measured by ELISA (R&D Systems, DGD150). An Agilent 1260/ABSCIEX 4000 LC/MS system was used to assay three samples of AC16 conditioned media for doxorubicin or doxorubicinol metabolite, using to respective standards (Sigma, 44583-1mg and Chem Cruz, sc495904). The internal standard was idarubicin (Sigma, I1656-10mg). Full methodology is specified in Supplementary methods.

**LC-MS for detection of doxorubicin and metabolite in conditioned media**

The concentration of doxorubicin and doxorubicinol (DOXol) was evaluated in conditioned media using a liquid chromatography mass spectrometry (LCMS) method. To prepare samples for LCMS, 100 µL of either blank, standard, quality control (QC) or conditioned media sample was firstly pipetted into an Eppendorf tube (doxorubicin for standards was obtained from Sigma, 44583-1mg, DOXol for standards was obtained from Chem Cruz, sc495904). Standards were prepared fresh on the day of the assay, ranging from 5-500 ng/mL in blank plasma. The internal standard was idarubicin (Sigma I1656-10 mg). 10 µL of internal standard working solution (0.5 µg/mL) was added. Then, 400 µL of acetonitrile was added to each tube and briefly vortexed, before being centrifuged at 14,000 rpm for 5 minutes at 20 °C.

Supernatant was transferred to a 12 mm borosilicate tube and dried down at 30 °C under nitrogen. Residue was reconstituted in 200 µL 0.1% formic acid (aq), then vortexed. 170 µL was transferred to limited volume insert, then 10 µL was injected onto the column. Chromatographic separation of doxorubicin and DOXol was achieved using a gradient chromatographic method (0.1% formic acid and acetonitrile) on a Zorbax Eclipse Plus C18 column (2.1 × 50 mm), ran for 7.5 minutes at a flow rate of 0.5 mL/minute. Reconstituted samples were analysed using an Agilent 1260/ ABSCIEX 4000 LC/MS system and Analyst Version 1.6.2 software (Applied Biosystems). The retention times and mass transitions (Q1/Q3) of doxorubicin, DOXol and the internal standard were: Doxorubicin 3.05 min, 544/398; DOXol 3.00 min, 546/399; internal standard idarubicin 3.15 min, 498/130.

A standard curve of known doxorubicin and DOXol samples (corrected for idarubicin internal standard) was created and used to calculate doxorubicin and DOXol concentrations in conditioned media samples. To ensure the validity of the assay, doxorubicin and DOXol QC samples (derived from separate drug stocks to doxorubicin/DOXol standards) of known concentrations (15, 150 and 400 ng/mL) were ran simultaneously with experimental samples. Validity of the calculated concentrations from the assay was determined based on acceptance criteria for the clinical application of this method: for ¾ standards concentrations and ⅔ of the QCs concentrations to lie between 75-125 % of expected values. Back-calculated concentrations of standards and QCs were within 69–124% of expected values for the run to be valid. Standard curves were linear between 0-500 ng/mL for doxorubicin and DOXol with R2 values > 0.99.

**Cytokine arrays**

AC16-conditioned medium was profiled for cytokines and growth factors after doxorubicin exposure (Eve Technologies, Human Cytokine 71-plex Discovery Assay).

A separate hiPSC-CM multiplex experiment (Eve Technologies, Human Cytokine 96-plex Discovery Assay) analysed day-4 cell lysates adjusted to equal total protein input using BCA assay (Thermo Scientific 23227). Fluorescence intensity (FI) measurements were plotted using hierarchical clustered heatmaps (Euclidean distance). Technical replicate FI measurements (n = 2-3) were averaged within each sample and log₂ transformed to compress the wide range of intensity data. Data was row-standardised to yield a Z-score, by subtracting the across-sample mean and dividing by the sample SD. Numerical FI measurements were retained when the corresponding concentration was reported as out of range (OOR). Clustered heatmaps used average-linkage hierarchical clustering with Euclidean distance on row-standardised values. Heatmaps were generated using the pheatmap package in RStudio (40).

**Immunofluorescence staining**

AC16 cells and iPSC-CMs were fixed, permeabilized, blocked and fluorescently labelled for various targets of interest using specific protocols and reagents listed in Supplementary Methods. All assays concluded with DAPI labelling (1 µg/mL, Invitrogen 62248) and mounting for storage at 4 °C (Fisher Scientific 15586276).

For AC16 p21 signal, fluorescence images were captured using a Zeiss AxioObserver Z1 inverted epifluorescence microscope, with a 40x oil immersion objective. 20 images of iPSC-CMs were taken in random areas per experiment (20 fields of view, FOVs, across 5 independent experiments). p21 signal intensity was quantified within DAPI-stained nuclear regions of interest, using a macro executed through FIJI/ImageJ (41). Nuclear size was quantified using a combination of manual and automated segmentation approaches in FIJI/ImageJ.

For AC16 TFAM/ATP5B signal, representative images were acquired using a 63x oil immersion objective on a Zeiss Confocal LSM 980 multiphoton instrument, with Airyscan super resolution imaging. Images for quantification acquired with an upright LSM 880 microscope with Airyscan detector (Carl Zeiss) using W Plan-Apochromat 40x/1.0 DIC VIS-IR M27 objective (equipment funded by Wellcome Trust 2017, 208339/Z/17/Z). For large images 3x3 or 4x4 tiles at zoom 1.8 were used to cover multiple cells, while z-slices were acquired with a z-step size of 6-7.5 µm. Airyscan processing was performed using the Airyscan processing function in the ZEN software. Mitochondrial network morphology in individual cells was analysed using the MiNa (Mitochondrial Network Analysis) script for FIJI/ImageJ. Original source code for the MiNA workflow can be found at https://github.com/StuartLab/MiNA. Otsu was used to threshold images (42), no other notable modifications were made to the original code.

For hiPSC-CM LC3 and p62 signal, images were captured using an LSM880 confocal microscope (Zeiss), images were processed to maximum intensity projections, and punctate fluorescent staining was quantified using a Python script executed through FIJI/ImageJ. Briefly, cells were detected using StarDist to segment DAPI-stained nuclei, LC3 and p62 background fluorescence (0.1% percentile) was estimated and subtracted from images, before detecting and quantifying LC3 and p62-spots per image. N = 4 independent experiments, each comprising 3-4 fields of view.

### **Quantitative Reverse transcriptase Polymerase chain reactions (qRT-PCR).**

For qRT-PCR, RNA was isolated from cells using the RNeasy kit system according to manufacturer’s instructions (Qiagen) and checked for quality (260/280 ratio) using a Nanodrop ND-8000 8-sample spectrophotometer (ThermoFisher). cDNA was synthesised from RNA using Meridian Bioscience Tetro cDNA Synthesis Kit (Scientific Laboratory Supplies, BIO65043), using random hexamer primers. RT-qPCR was carried out using SYBR chemistry (PowerUp SYBR Green Master Mix, ThermoFisher Scientific A25742), each reaction comprising 12.5 ng of cDNA, oligonucleotide primers (Integrated DNA Technologies), nuclease-free water and SYBR Green Master Mix. qPCR was performed using a QuantStudio 7 Flex Real-Time PCR system (Applied Biosystems, 4485701). Relative transcript expression was calculated with the standard ΔΔCT method and normalised to *HPRT1* and *ACTB* as a combined endogenous control. 5’ – 3’ sequences of primers used are as follows: *CDKN1A* TCT CAG GGT CGA AAA CGG C and GCA GAA GAT GTA GAG CGG GC, *PURPL* CGT GTG AAA AGA ACC CAG GTA and CGC CTG GTA AAA CAA CCA GT, *GDF15* TCC GGA TAC TCA CGC CAG AA and GTC ACG TCC CAC GAC CTT G, *NPPB* ATT AAG AGG AAG TCC TGG C and AAA TGA GTC ACT TCA AAG GC, *HPRT1* TGA CCA GTC AAC AGG GGA C and CTT CGT GGG GTC CTT TTC AC, *ACTB* GAC GAC ATG GAG AAA ATC TG and ATG ATC TGG GTC ATC TTC TC.

### **Bulk RNA sequencing and downstream analyses**

hiPSC-CMs were lysed in 1% v/v β-mercaptoethanol (Sigma Aldrich M6250) Buffer RLT (Qiagen 79216) and stored at -80 C before being sent to Genewiz (Azenta Life Sciences, UK), a commercial facility, for processing. RNA was extracted using an RNeasy Mini kit (Qiagen 74106), then the concentration and integrity of RNA was checked using a Qubit 4.0 Fluorometer (ThermoFisher Scientific, Waltham, MA, USA) and a 5600 Fragment Analyzer (Agilent Technologies, Palo Alto, CA, USA), respectively. rRNA depletion was used to optimally detect non-coding RNA species. HCFs were similarly lysed in situ and processed by Genewiz.

Raw sequencing reads were processed by Genewiz, using an Illumina 2x150 bp configuration. For analysis of hiPSC-CM samples, number of reads ranged from 42,138.292 to 67,921,638, with a median read number of 52,508,246. We performed additional checks on acquired fastq data using FastQC version 0.12.1 (https://www.bioinformatics.babraham.ac.uk/projects/fastqc/) and Trim Galore! version 0.6.10 (https://www.bioinformatics.babraham.ac.uk/projects/trim_galore/), to independently assure adapter removal and read quality. Gene expression quantification was performed using Salmon (version 1.10.3) (43), via quasi-mapping to the human reference genome (GRCh38) and estimation of transcript-level abundance. HCF raw data was similarly quality controlled and pre-processed.

Subsequent data analysis was performed using R (version 4.5.2; R Core Team 2026) (44). All packages are available from Bioconductor (45). General data manipulation was performed using dplyr (46). Transcript-level quantifications were imported into R using tximport to generate gene‑level count matrices for downstream differential expression analysis with DESeq2 (version 1.50.0) (47). EMBL-EBI GENCODE v49 (reference chromosomes only) was used to annotate genes. Variance-stabilised counts were used to generate heatmaps of transcript expression data and visualised using pheatmap (40). A Benjamini-Hochberg correction was applied to account for multiple testing of DEGs. Volcano plots to show DEGs in pairwise comparisons were generated using ggplot2 (version 4.0.1), with significance threshold padj < 0.05 and log2FC > |0.58|. Gene set enrichment analysis (GSEA) for various pathways/terms in relevant databases (such as Gene Ontology, KEGG, Reactome) was performed using fgsea package (42). Bar charts and ridge plots were created using GraphPad Prism (version 11.2.0 for Windows, GraphPad Software, Boston, Massachusetts USA, [www.graphpad.com](http://www.graphpad.com)) or plotEnrichmentData/ggplot functions.

Published senescence-associated gene sets from Saul et al. (SenMayo) and Fridman et al. were downloaded from gsea-msigdb.org (M45803 and M9143, respectively). To conceptually identify SQ-1 “rescued” genes in hiPSC-CMs, a DEG was defined as padj < 0.05 and log2FC > |0.58|. To conceptually identify SQ-1 “rescued” genes in HCFs cultured in drug-exposed hiPSC-CM conditioned media, a DEG was defined as padj < 0.05 and log2FC > |0|.

### **Statistics and data availability**

Unpaired Student’s *t* tests compared AC16 mitochondrial measurements (18 regions of interest) and AC16 RT-qPCR measurements (3 independent experiments). Relative expression was calculated by the ΔΔCt method using *HPRT1* and *ACTB* as reference genes. Nuclear p21 and nuclear area were measured in 5 hiPSC-CM experiments with 20 fields per experiment. Ordinary one-way ANOVA was used for LC3/p62 puncta (4 experiments, 3–4 fields per experiment). Two-way ANOVA assessed and MCF-7 viability by priming treatment and concentration (*n* = 3). These assays were analysed in GraphPad Prism 11.2.0, with *P* < 0.05 as the significance threshold.

Unpaired Student’s *t* tests compared analyte concentrations in AC16 conditioned medium (71-plex cytokine and 3-plex TGF-β panels, 3 samples per group) and hiPSC-CM lysates (up to 6 per group) and GDF15 ELISA. For the 96-plex lysate assay, two-sided tests used untransformed sample-average concentrations. Missing and below-range concentration entries were omitted for the affected analyte. Figures report nominal *P* values. A separate Benjamini–Hochberg adjustment was calculated across all 96 lysate analytes. Heatmaps display fluorescence intensity standardised within each analyte. For lysates, technical measurements were averaged per sample, log₂-transformed and converted to row z-scores before average-linkage clustering with Euclidean distance. Numeric fluorescence was retained when the corresponding concentration was out of range.

The two hiPSC-CM sequencing experiments included 5 and 6 samples per group, respectively. The fibroblast heatmap included 6 samples per condition. Salmon 1.10.3 transcript estimates (GRCh38, GENCODE v49) were summarised at gene level with tximport and analysed in DESeq2 1.50.0 (R 4.5.2). Gene-wise *P* values were adjusted by the Benjamini–Hochberg method within each contrast. Primary hiPSC-CM gene lists required adjusted *P* < 0.05 and absolute log₂ fold change > 0.58. Fibroblast gene lists used adjusted *P* < 0.05 without a minimum fold change. To identify responses opposed by SQ-1, we selected genes meeting the primary criteria for that cell type in both comparisons (doxorubicin vs vehicle and SQ-1 plus doxorubicin vs doxorubicin alone) with log₂ fold changes of opposite sign. The selected fibroblast genes displayed in Figure 8E–F also met an absolute shrunken log₂ fold change ≥ 0.1.

Ranked gene lists were analysed with *fgsea* using Hallmark, Gene Ontology, Reactome, KEGG and MitoCarta gene sets, alongside the SenMayo (M45803) and Fridman senescence-up (M9143) signatures. Opposing pathway responses required normalised enrichment scores of opposite sign and adjusted *P* < 0.05 in both contrasts. Leading-edge genes were classified using gene-level adjusted *P* < 0.05 without a minimum fold change.

**Table 1 | Details for Cell lines used in study.**

| **Cell type** | **Vendor and cat. #** | **Passage Range** | **Culture media** | **Culture conditions** |
| --- | --- | --- | --- | --- |
| AC16 | Merck Millipore SCC109 | 1-10 | DMEM/F-12 basal media (Sigma D8437), + 10% FBS (gibco 10500-064) + 1% penicillin/  streptomycin (Sigma P4458) | Media change every 2-3 days. Passage at 80% confluence. |
| Human cardiac fibroblasts | PromoCell C-12375 | 1-4 | Fibroblast Growth Medium 3 (PromoCell C-23025) |  |
| iPSC-CM | FujiFilm CDI 01434 | N/A | Plating Medium upon plating and Maintenance Medium onwards (FujiFilm CDI) | Culture on 5 µg/mL fibronectin-coated TC plastic (Merck ECM00). Media change every 48 hrs, assay only 4 days post-plating onwards |

**Table 2 | Reagents and protocols of immunofluorescent labelling in AC16s and iPSC-CMs**

| **Experiment summary** | **Fixation method** | **Permeabilization method** | **Blocking method** | **Primary Ab** | **Secondary Ab** |
| --- | --- | --- | --- | --- | --- |
| p21 expression in AC16 cells | 4% PFA, 20 mins at RT | 0.1% Triton X-100, 10 mins at RT | 1% BSA in PBST, 30 mins at RT | Abcam ab7960, 1:200 | Invitrogen A21206, 1:1000 |
| Mitochondrial architecture in AC16 cells (TFAM and ATP5B) | 1:1 ratio of 4% PFA with culture medium (10 mins), followed by 4% PFA for 10 mins | 0.2% Triton X-100, 15 mins at RT | 5% goat serum (Sigma G9023) in PBST, 1 hr at RT | Cell  Signalling D5C8, 1:500 | Invitrogen A21069, 1:500 |
|  |  |  |  | Abcam ab14730,  1:500 | Invitrogen A11001, 1:500 |
| Autophagosome labelling in iPSC-CMs (LC3 and p62) | Ice-cold methanol, 4 mins at  -20 °C | | 5% donkey serum (Sigma D9663) in PBS,1 hr at RT | Cell Signalling 3868, 1:500 | Invitrogen A21206, 1:1000 |
|  |  |  |  | BD Biosciences 610832, 1:500 | Invitrogen A21203, 1:1000 |
